# PER2 phosphorylation defines a molecular link between the circadian clock and mood regulation

**DOI:** 10.64898/2026.12.21.775938

**Authors:** Atsuko Takano-Hayata, Yosuke Yamawaki, Kiyomichi Imamura, Toshihiko Shirafuji, Kota Tamada, Fumiyuki Hatanaka, Jihwan Myung, Hiroko Okubo, Moe Nakanishi, Asako Furuya, Kosuke Torigata, Taro Tachibana, Shun Matsuzawa, Yoshiro Kishi, Manabu Abe, Kenji Sakimura, Shintaro Iwasaki, Yoshimasa Asano, Yoshitaka Fukada, Liza Ashbrook, Ying-Hui Fu, Louis J Ptáček, Toru Takumi

**Affiliations:** Osaka Bioscience Institute, Suita, Osaka 565-0874, Japan; Department of Pharmacology, Graduate School of Dentistry, The University of Osaka, Suita, Osaka 565-0871, Japan; Graduate School of Biomedical Sciences, Hiroshima University, Minami, Hiroshima 734-8553, Japan; Department of Advanced Pharmacology, Daiichi University of Pharmacy, Minami, Fukuoka 815-8511, Japan; RIKEN Brain Science Institute, Wako, Saitama 351-0198, Japan; Department of Physiology and Cell Biology, Kobe University School of Medicine, Chuo, Kobe 650-0017, Japan; Graduate School of Engineering, Osaka Metropolitan University, Sumiyoshi, Osaka 558-8585, Japan; Medical & Biological Laboratories Co., Ltd, Minato, Tokyo 105-0012, Japan; Department of Animal Model Development, Brain Research Institute, Niigata University, Chuo, Niigata 951-8585, Japan; RNA Systems Biochemistry Laboratory, Pioneering Research Institute, RIKEN, Wako, Saitama 351-0198, Japan; Department of Computational Biology and Medical Sciences, Graduate School of Frontier Sciences, The University of Tokyo, Kashiwa, Chiba 277-8561, Japan; Department of Biological Sciences, School of Science, The University of Tokyo, Bunkyo, Tokyo 113-0033, Japan; Department of Neurology, University of California San Francisco, San Francisco, CA 94158-2324, USA

## Abstract

Mood disorders and circadian disruption are tightly intertwined, yet the molecular mechanisms that couple stress responses to the circadian clock remain poorly defined. Here we identify phosphorylation of the core clock protein PER2 as a mechanistic link between circadian timing and stress resilience. Chronic stress reduced inhibitory phosphorylation of GSK3β in the brain, consistent with increased GSK3β activity. Biochemical and cellular analyses identified Ser977 of PER2 as a functional GSK3β-dependent phosphorylation site required for lithium-induced modulation of circadian rhythms. Mice carrying a phosphorylation-deficient PER2 S977A mutation showed a markedly shortened circadian period and advanced behavioral phase, resembling familial advanced sleep phase. Unexpectedly, these mice were resistant to learned helplessness and chronic social defeat stress. Transcriptomic profiling of the prefrontal cortex further showed that PER2 S977A mice share gene-expression signatures with previously defined stress-resilient mice. Human familial advanced sleep phase individuals carrying a PER2 variant within the corresponding phosphorylation motif support the relevance of this pathway to human sleep phenotypes. These findings establish PER2 phosphorylation as a molecular bridge between the circadian clock and stress resilience, and provide a framework for exploring clock-based mechanisms in mood disorders.

## Introduction

Mood disorders and circadian disruption are among the most consistently co-occurring features of psychiatric illness^1–9^. Disturbed sleep, altered daily activity rhythms, and seasonal or diurnal fluctuations in mood are common in depression and bipolar disorder, and interventions that stabilize biological rhythms, such as light therapy^10^ and social rhythm therapy^11^, can improve mood symptoms. Conversely, genetic and environmental perturbations of the circadian system have been associated with vulnerability to affective disorders. These observations have long suggested that mood regulation and the circadian clock are biologically intertwined. However, despite extensive clinical and behavioural evidence, the molecular mechanism that directly links stress-induced mood dysregulation to circadian timing remains unclear.

One possibility is that mood and circadian phenotypes are coordinated through a shared signalling pathway that converges on core clock machinery. Glycogen synthase kinase 3β (GSK3β) is a compelling candidate for such a pathway because it is inhibited by lithium, a prototypical mood stabilizer^1^, and is also known to regulate circadian period^12,13^. Yet the relevant downstream substrate through which GSK3β might coordinate mood-related behaviour with circadian timing has not been defined. In particular, whether a specific post-translational modification of a clock protein can couple stress responses to behavioural resilience has remained unknown.

Here, we identify phosphorylation of the core clock protein PER2 at Ser977 as such a molecular link. Chronic stress disrupts the normal temporal regulation of GSK3β activity in the brain, and PER2 functions as a critical downstream substrate through which GSK3β controls circadian period. We define Ser977 as a functional GSK3β-dependent phosphorylation site on PER2 and show that preventing this phosphorylation in mice produces a familial advanced sleep phase (FASP)-like circadian phenotype. Unexpectedly, the same mutation confers resistance to learned helplessness (LH) and chronic social defeat stress (CSDS). At the molecular level, prefrontal cortical transcriptomes of PER2 S977A mice converge with those of established stress-resilient mice. Thus, a single phosphorylation event in a core clock protein coordinates circadian timing with stress resilience, providing a mechanistic explanation for the long-recognized association between circadian disruption and mood disorders.

## Results

### Chronic stress disrupts the rhythmic GSK3β phosphorylation

To investigate molecular signalling pathways associated with stress-induced behavioural dysfunction, we first established a learned helplessness (LH) paradigm in rats, a species commonly used for this model and more sensitive to LH induction than mice^14^. In the LH paradigm, rats were exposed to inescapable shock (IS) 4 times, as shown in **Figure 1a**. On day 9, we evaluated the subjects by an escape test (ET) and determined whether they had acquired helplessness or not (**Fig. 1a**). In this model, 73% of rats met the operational criteria LH and repeated IS enabled the rats to retain LH for longer durations, at least 4 weeks after the conditioning (**Fig. 1b**). LH rats treated with lithium chloride (LiCl), a mood stabilizer widely used in the treatment of depression in bipolar disorders^1^, exhibited a significant increase in escape attempts compared with LH rats provided with water as a control (**Fig. 1c**). Lithium is also known to influence the circadian clock^12,13^ and to regulate the phosphorylation of GSK3β, leading to altered locomotor activity. Thus, we hypothesized that GSK3β is a key molecule mediating mood homeostasis and the circadian clockwork. We estimated the temporal activity levels of GSK3β in LH and control rats using phospho-GSK3β (Ser9). GSK3β Ser9 phosphorylation decreases GSK3β activity, and a decrease in the GSK3β Ser9 band would consequently imply promotion of GSK3β activity. In control rodents, the GSK3β phosphorylation levels showed circadian changes both in the suprachiasmatic nucleus (SCN) (**Fig. 1d**) and prefrontal cortex (PFC) (**Fig. 1e**). By contrast, in LH rats, the phosphorylation levels remained low throughout the day (**Fig. 1d, e**).

**Figure 1.**
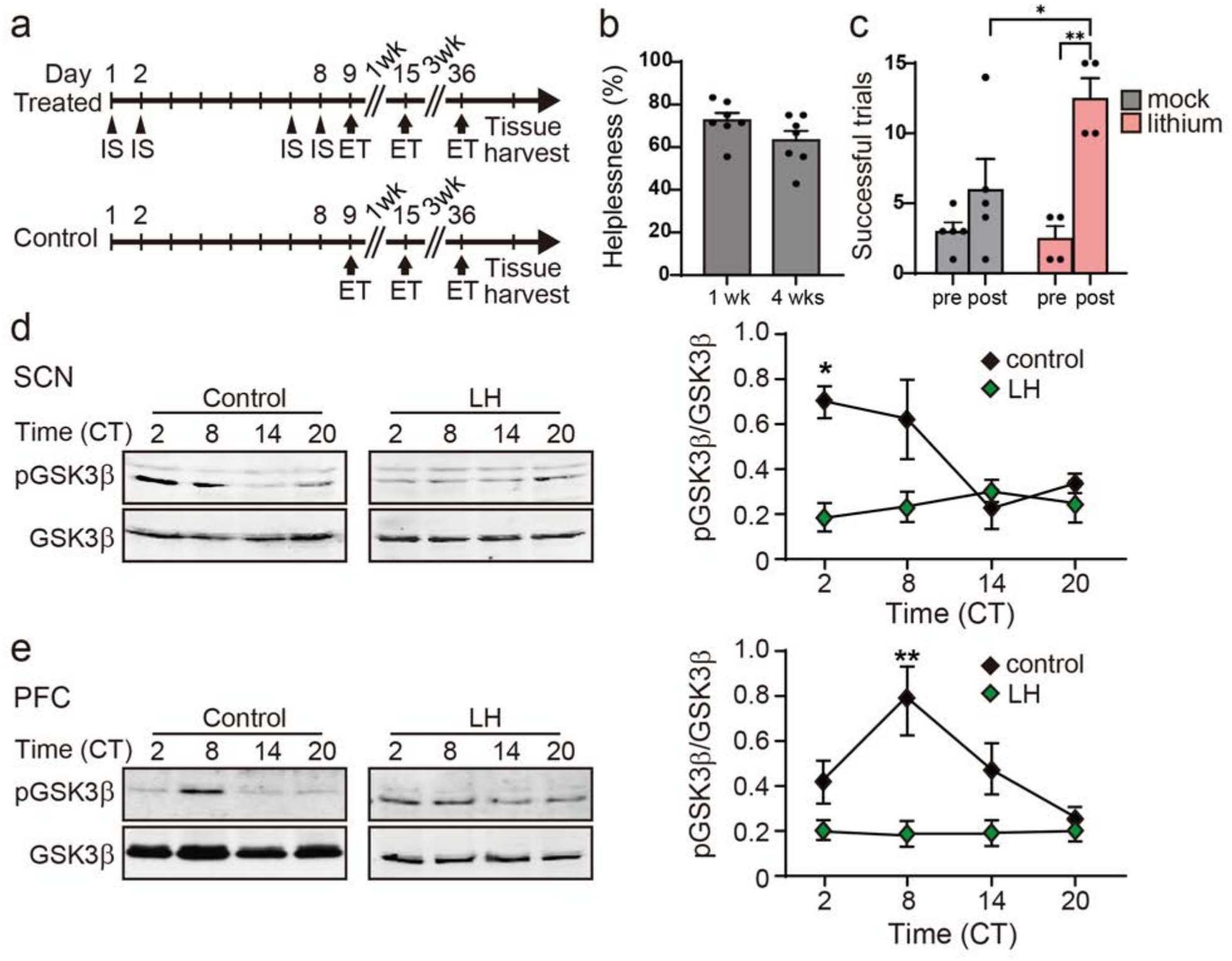
Chronic stress disrupts rhythmic GSK3β phosphorylation. **a**, Schematic of the LH paradigm. IS, inescapable shock; ET, escape test. **b**, Persistence of helplessness, quantified as the percentage of rats meeting LH criteria at 1 and 4 weeks after the first ET. Data are means ± SEM from 7 independent experiments. **c**, Effect of lithium treatment on escape performance, quantified as the number of successful escapes during 15 ET trials. Data are mean ± SEM; two-way ANOVA followed by Bonferroni’s multiple comparison test, mock, *n* = 5; lithium, *n* = 4; \**p* = 0.0154, \*\**p* = 0.0014. **d**, **e**, Temporal profiles of phosphorylated GSK3β and total GSK3β protein levels in the SCN (**d**) and PFC (**e**) of control and LH rats. Left, representative immunoblots; right, quantification of the pGSK3β/GSK3β ratio. CT, circadian time. Data are mean ± SEM; two-way ANOVA followed by Bonferroni’s multiple comparison test, **n** = 3; \**p* = 0.0231, \*\**p* = 0.0016.

To determine whether altered GSK3β activity is a shared feature of stress-induced depression-related states, we next used another stress model, a chronic unpredictable stress (CUS)^15^ paradigm (**Fig. S1a**). Under CUS, the sucrose preference and consumption were decreased (**Fig. S1b**), and the phosphorylation levels of GSK3β were downregulated in the PFC throughout the day (**Fig. S1c, d**). Together, these results indicate that chronic stress induces depression-related behavioural changes accompanied by increased GSK3β activity.

To determine whether GSK3β is involved in lithium’s effects on circadian rhythms, we examined the effects of lithium on the cellular rhythms of fibroblasts derived from GSK3β-deficient mice using a combination of luciferase reporter and photometry techniques (*in vitro* real-time oscillation monitoring system, IV-ROMS)^16^.

In wild-type (WT) mouse embryonic fibroblasts (MEFs), lithium lengthened the periods of cellular rhythms in a dose-dependent manner compared with untreated fibroblasts. In contrast, lithium did not affect the circadian periods of MEFs from GSK3β-deficient mice (**Fig. 2a**). These results indicate that GSK3β is a direct target of the lithium signalling pathway in circadian rhythms.

**Figure 2.**
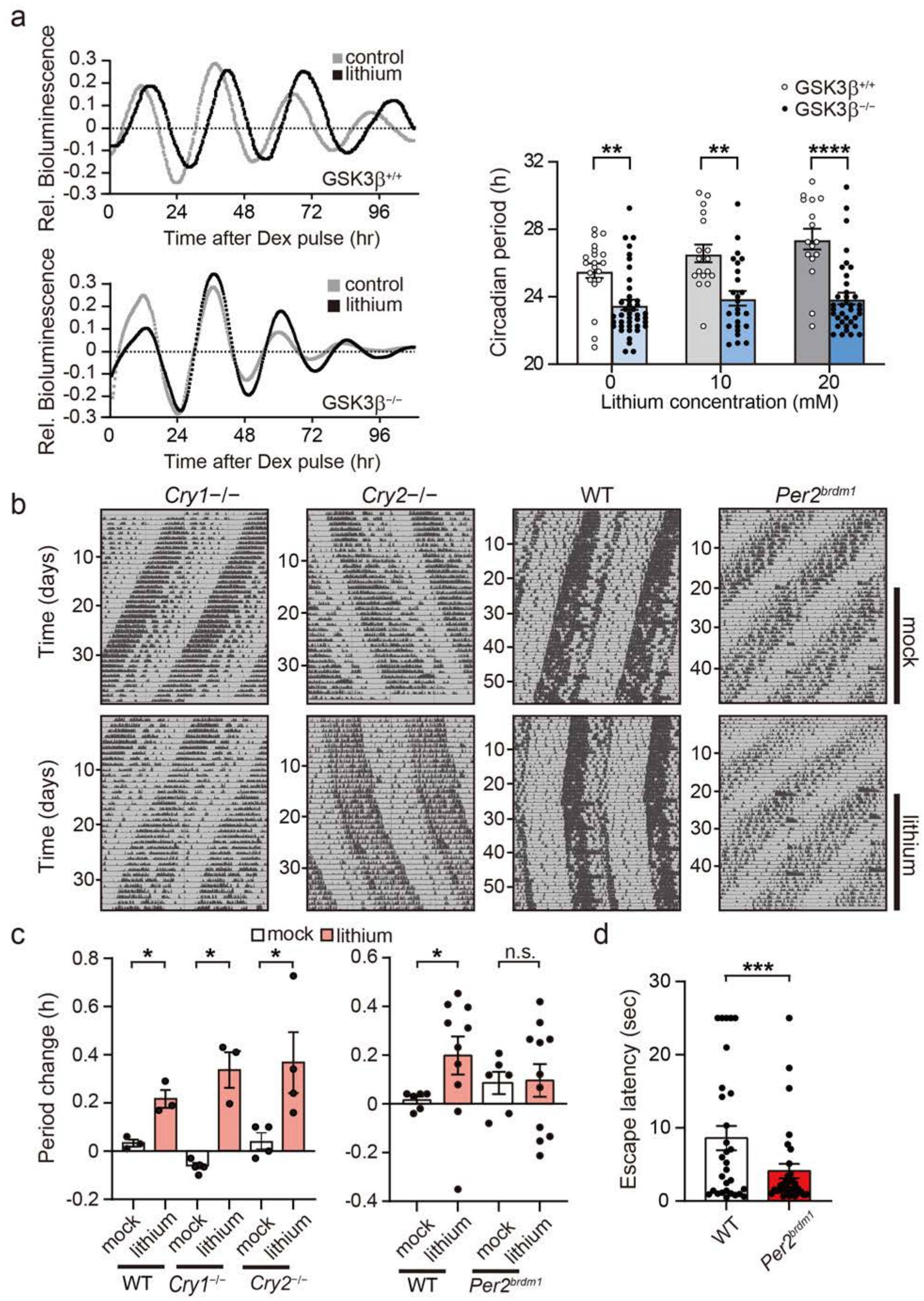
PER2 mediates GSK3β-dependent regulation of circadian period. **a**, Effect of lithium treatment on circadian period in GSK3β-deficient MEFs monitored using an *in vitro* bioluminescence system. Cellular rhythms were recorded from *Bmal1*-luc transcriptional oscillations in GSK3β^−/−^ MEFs with or without 20 mM LiCl after dexamethasone synchronization. Bioluminescence was integrated for 1 min at 15 min intervals and detrended. Representative traces from three independent experiments are shown. Right, quantification of the circadian period. Data are mean ± SEM; two-way ANOVA followed by Bonferroni’s multiple comparison test; \*\**p* = 0.0069 (0 mM), \*\**p* = 0.0012 (10 mM), \*\*\*\**p* < 0.0001 (20 mM). **b**, Effects of lithium administration on locomotor activity rhythms in WT, *Cry1*^−/−^, *Cry2*^−/−^, and *Per2^Brdm1^* mice under DD. Representative double-plotted actograms are shown for mice with (bottom) or without (top) 20 mM LiCl administration. **c**, Quantification of free-running periods in WT, *Cry1*^−/−^, *Cry2*^−/−^, and *Per2^Brdm1^* mice with or without lithium treatment. Data are mean ± SEM; two-sided unpaired *t*-tests. WT, *n* = 3, *p* = 0.01; *Cry1*^−/−^, mock *n* = 4, lithium *n* = 3, *p* = 0.0004; *Cry2*^−/−^, *n* = 4, *p* = 0.0474; WT mock *n* = 6, lithium *n* = 10, *p* = 0.0413; *Per2^Brdm1^*, mock *n* = 6, lithium *n* = 11, not significant. **d**, Effect of PER2 loss-of-function on LH. Average escape latency during 15 escape trials is shown for WT and *Per2^Brdm1^* mice exposed to inescapable shock. Data are mean ± SEM; two-sided unpaired *t*-test; WT, *n* = 30; *Per2^Brdm1^*, *n* = 35, \*\*\**p* = 0.0008.

### Clock proteins are candidate targets of GSK3β

GSK3β is likely the molecular link between circadian rhythms and stress-related mood phenotypes including depression. We next sought to identify the clock protein substrate through which GSK3β acts. To address this question, we systematically performed biochemical analyses using a series of canonical clock proteins. *In vitro* kinase assays showed that PER2, BMAL1, REV-ERBα, CRY1, and CRY2 were phosphorylated by GSK3β, whereas no phosphorylation was observed for CLOCK and NPAS2 (**Fig. S2a**). *In vitro* pull-down assays using GST-fused clock proteins showed that PER2, BMAL1, CRY1, and CRY2 were bound with GSK3β, whereas GSK3β binding was not detected for CLOCK, NPAS2, and REV-ERBα (**Fig. S2b**). When both the clock genes and GSK3β were co-transfected into COS-7 cells, PER1, PER2, CRY1, CRY2, and BMAL1 were phosphorylated in the presence of GSK3β, whereas no phosphorylated band appeared for PER3, CLOCK, NPAS2, and REV-ERBα (**Fig. S2c**). Furthermore, mouse brain extracts immunoprecipitated by GSK3β were detected with PER2, CRY1, and CRY2 antibodies (**Fig. S2d**), suggesting that these 3 clock proteins endogenously bind to GSK3β in the brain. These biochemical analyses suggest that PER2, CRY1, and CRY2 are plausible target clock proteins of GSK3β, although we cannot rule out REV-ERBα^17^.

### PER2 mediates the effect of lithium on circadian period

To confirm that these candidate proteins are indeed involved in the lithium signalling pathway, we next examined knockout mice for each clock gene and their cells. In locomotor activity rhythm experiments, lithium lengthened the periods of both *Cry1* and *Cry2* knockout mice, as observed in WT mice (**Fig. 2b**). In fact, the periods of locomotor activity in *Cry1* and *Cry2* knockout mice were 22.35 ± 0.32 h and 24.51 ± 0.15 h, respectively, both of which are consistent with previously published data^18,19^. Following lithium treatment, the periods of *Cry1* and *Cry2* knockout mice were lengthened to 23.58 ± 0.02 h and 24.95 ± 0.17 h, respectively (**Fig. 2c**). In line with the *in vivo* data, lithium also lengthened the periods of both *Cry1* and *Cry2*-deficient MEFs (**Fig. S3a, b**). The circadian periods of *Rev-erbα*-deficient MEFs also lengthened when lithium was added (**Fig. S3c**). The circadian periods of *Cry1*, *Cry2*, and *Rev-erbα*-deficient MEFs were 23.39 ± 0.49 h, 24.14 ± 0.64 h, and 23.57± 0.53 h, respectively, and lithium treatment lengthened these periods to 28.40 ± 0.70 h, 28.55 ± 0.98 h, and 26.55 ± 0.92 h, respectively (**Fig. S3d**). These results indicate that CRY1, CRY2, and REV-ERBα are unlikely to be the targets of GSK3β in the lithium signalling pathway.

In contrast, lithium did not significantly affect the period of locomotor activity rhythms in *Per2*-deficient mice (*mPer2^Brdm1^*) (**Fig. 2b, c**), which had 87 amino acids of the PAS domain deleted^20^. These amino acids include binding sites for GSK3β^21^, and thus their removal prevents phosphorylation by GSK3β^22^. In light of lithium’s effects under these conditions, PER2 is a reasonable functional candidate target for GSK3β.

### *Per2* mutant mice are resistant to learned helplessness

Since PER2 is involved in lithium’s effects on the circadian rhythm, we asked how *mPer2^Brdm1^* mice respond in the LH test. Consistent with a previous study^23^, individual responses of WT mice were highly heterogeneous within the IS group (**Fig. 2d**). Surprisingly, *mPer2^Brdm1^* mice exposed to IS showed significantly shorter escape latencies than WT mice (**Fig. 2d**). The absence of LH in *mPer2^Brdm1^* mice implies that PER2 influences behavioural responses in at least one stress-induced depression-related paradigm, LH. These results suggest that PER2 phosphorylation may regulate both mood and circadian rhythms.

### S977 on PER2 is a functional GSK3β phosphorylation site

To determine the phosphorylation sites in PER2 for GSK3β, we used a series of PER2 fragments (F1-F5, see **Fig. 3a**). *In vitro* kinase assays showed that the F2 and F5 fragments of PER2 and full-length PER2 were phosphorylated by GSK3β, whereas the F1, F3, and F4 fragments were not phosphorylated (**Fig. 3b**). To further identify the phosphorylation sites, we searched for potential consensus sequences for GSK3β phosphorylation. *In vitro* kinase assays using mutants of potential phosphorylation sites suggested that serine residues at 478, 977, and 1107 are possible sites for phosphorylation by GSK3β (**Fig. 3c**). To determine whether these phosphorylation sites are functional, we examined the cellular circadian rhythms of MEFs derived from *Bmal1*-*ELuc* mice^24^ in which WT or mutant PER2 was introduced. Lithium lengthened the periods of cellular rhythms in WT, S478A, and S1107A PER2 as well as in control MEFs, whereas no significant alteration of circadian period was observed in S977A PER2 (**Fig. 3d**). These results suggest that PER2 is a downstream molecular target of GSK3β and that Ser977 is a functional PER2 phosphorylation site required for lithium-dependent modulation of circadian period.

**Figure 3.**
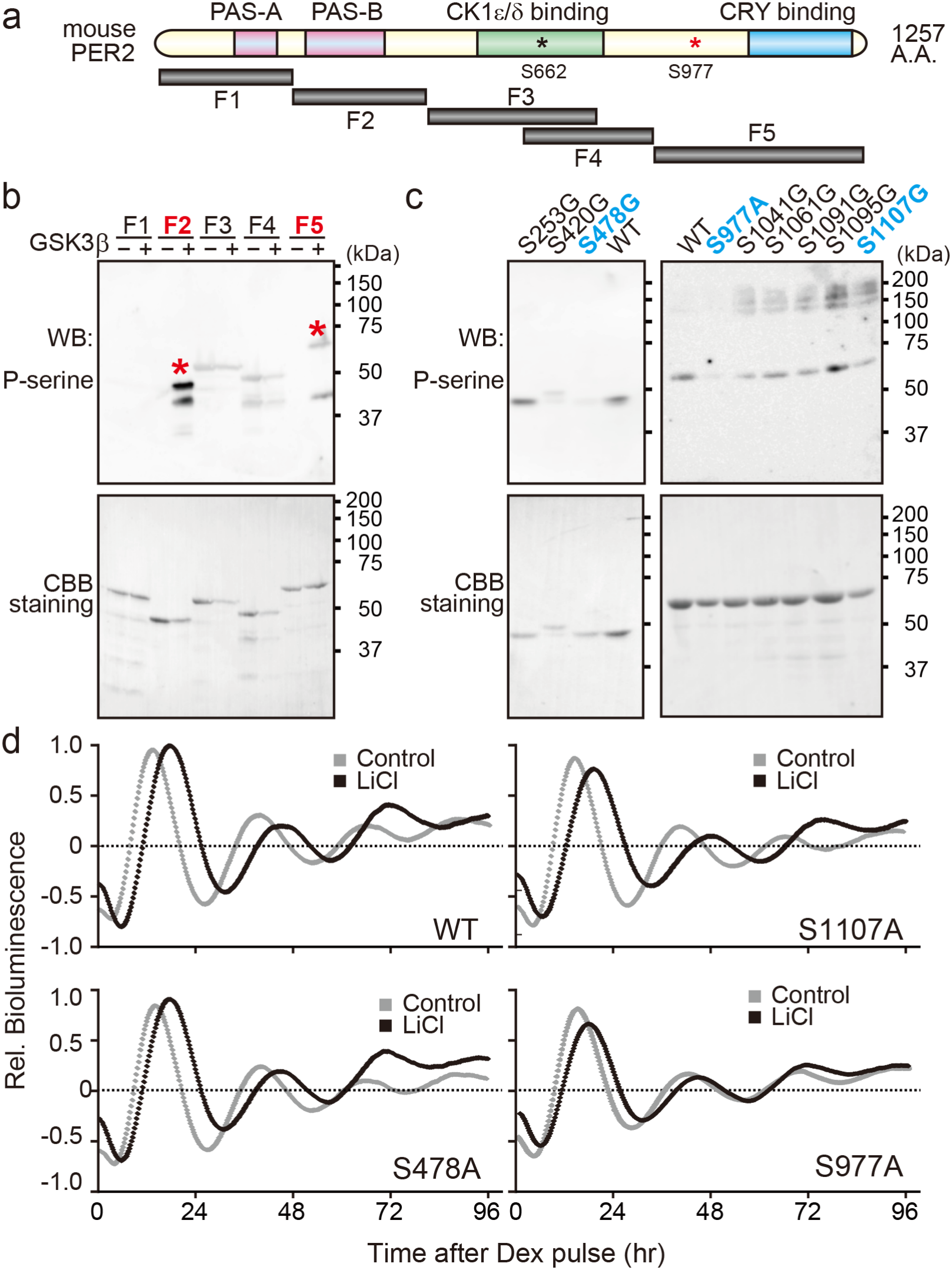
PER2 S977 is a functional GSK3β phosphorylation site. **a**, Schematic representation of mPER2 protein structure. The PAS-A and PAS-B domains, CKIδ/ε-binding region, and CRY-binding region are shown. Five GST-mPER2 fragments were generated: amino acids 1-246, F1; 247-488, F2; 489-753, F3; 625-883, F4; 884-1257, F5. Ser662, the FSAP-associated CKIδ target site, and Ser977, the site examined in this study, are indicated. **b**, **c**, *In vitro* kinase assays to identify PER2 regions and residues phosphorylated by GSK3β. Recombinant GST-mPER2 fragments were incubated with GSK3β and analysed by immunoblotting using an anti-phospho-serine antibody and by Coomassie Brilliant Blue staining. **b**, Phosphorylated substrate bands are indicated by red asterisks. Serine residues within predicted GSK3β phosphorylation motifs are shown in red. **c**, Phosphorylation signals from mutant mPER2 F2 (left) and F5 (right) fragments. Candidate GSK3β-targeted residues are shown in blue. **d**, Effect of PER2 phosphorylation-site mutation on lithium-dependent modulation of cellular circadian period. *Bmal1-ELuc* MEFs were transfected with WT, S478A, S977A or S1107A PER2 under the native m*Per2* promoter. Cellular rhythms were recorded with or without 20 mM LiCl treatment after dexamethasone synchronization. Bioluminescence was integrated for 1 min at 15 min intervals and detrended. Representative traces from three independent experiments are shown.

We generated an antibody against phosphorylation at S977 on PER2. The phosphorylation level of PER2 S977 increased with co-expression of GSK3β, and the phosphorylation signal was eliminated by lambda protein phosphatase treatment or by expression of mutant S977A PER2 (**Fig. S4a**). Moreover, the phosphorylation signal was specific to PER2 and was diminished by treatment with the GSK3β inhibitors, CHIR99021 and SB216763 (**Fig. S4b**), although the inhibition was not complete. Interestingly, the serine residue corresponding to S977 in mouse PER2 is also conserved across species as well as in PER1 and PER3 (**Fig. S4c**), suggesting the physiological importance of this phosphorylation. S977 matches the consensus motif by GSK3β phosphorylation “S-X-X-X-S-P” (Fig. S4c), in which the C-terminal serine (S981) is usually phosphorylated by another kinase before GSK3β phosphorylates the N-terminal serine (S977). Indeed, the phosphorylation signal was not detected or dramatically reduced in PER2 mutants at S977, S981, and P982 even under co-expression of GSK3β (**Fig. S4d**), indicating that phosphorylation of S981 by another priming kinase is required for phosphorylation at S977.

### PER2 S977 regulates circadian period *in vivo*

Based on our results, we hypothesized that PER2 S977 phosphorylation is a key link between the circadian clock and mood (**Fig. S5**). To test this hypothesis, we designed mutant mice carrying a Ser-to-Ala mutation at PER2 amino acid 977. We constructed a targeting vector with a nucleotide substitution that encodes the S977A mutation in the *Per2* gene (**Fig. S6a, b**). Homologous recombination and the induced point mutation were confirmed by Southern blot analysis and PCR (**Fig. S6c, d**). Although the PER2 phosphorylation signals at S977 were detected in the liver, whole-brains, and SCN of WT mice, these signals were absent in S977A homozygous mutants (**Fig. S7a, b**). Moreover, in WT mice, diurnal variations in these signals were observed, consistent with the daily cycles of GSK3β activity (**Fig. S7b**; see also Iitaka *et al*.^21^). These data strongly support our model that PER2 S977 is phosphorylated by GSK3β *in vivo*.

To evaluate the *in vivo* role of the PER2 phosphorylation signal in circadian rhythms, we monitored spontaneous locomotor rhythms in S977A knock-in (KI) mice. The S977A KI mice exhibited unclear activity onsets and phase advances of activity rhythms under 12-hr light/12-hr dark (LD) conditions (**Fig. 4a, b** and **S7c, d**), while total activity levels were indistinguishable from WT (**Fig. S7c**). When transferred to constant dark (DD) conditions, the S977A mice showed free-running periods (τ) < 2 hr shorter than WT (WT: 23.73 ± 0.03 hr, homo: 21.51 ± 0.04 hr, **Fig. 4a** and **S7e**) with total activity levels equivalent to those of WT (**Fig. S7f**). The S977A heterozygous mutants similarly showed shorter periods (τ = 23.07 ± 0.02, **Fig. 4a-c** and **S7c-e**) with fewer effects than homozygotes in a dose-dependent manner. We then tested WT and S977A homozygous mice in LD 13:13 and 11:11, respectively (T-cycle). The activity onset of WT mice became unclear in LD 13:13, whereas that of homozygotes normalized under the LD 11:11 condition (**Fig. S7g, h**), indicating that the advanced activity onset is due to the shortened endogenous τ period of mutants. These data demonstrate that S977A mice have a phenotype corresponding to human advanced sleep phase (ASP)^25^, with activity onset 4–6 hr before lights go out and activity offset before lights come on. ASP-like phenotypes were also observed in peripheral tissues of S977A mice. Under LD, the temporal expression profiles of clock genes were markedly phase-advanced in the S977A mouse liver (**Fig. 4d**). We further crossed the S977A with *Bmal1-ELuc* mice^24^ and established MEFs (*Bmal1-ELuc*/WT and *Bmal1-ELuc*/S977A) to visualize cellular rhythms. The circadian period of S977A MEFs was shorter than that of WT MEFs, consistent with their behavioural rhythms (WT: 23.21 ± 0.13 hr, S977A: 21.19 ± 0.12 hr; **Fig. 4e**). Collectively, the S977A mutation exhibits ASP-like phenotypes, and the phosphorylation signal at S977 plays a critical role in determining circadian period.

**Figure 4.**
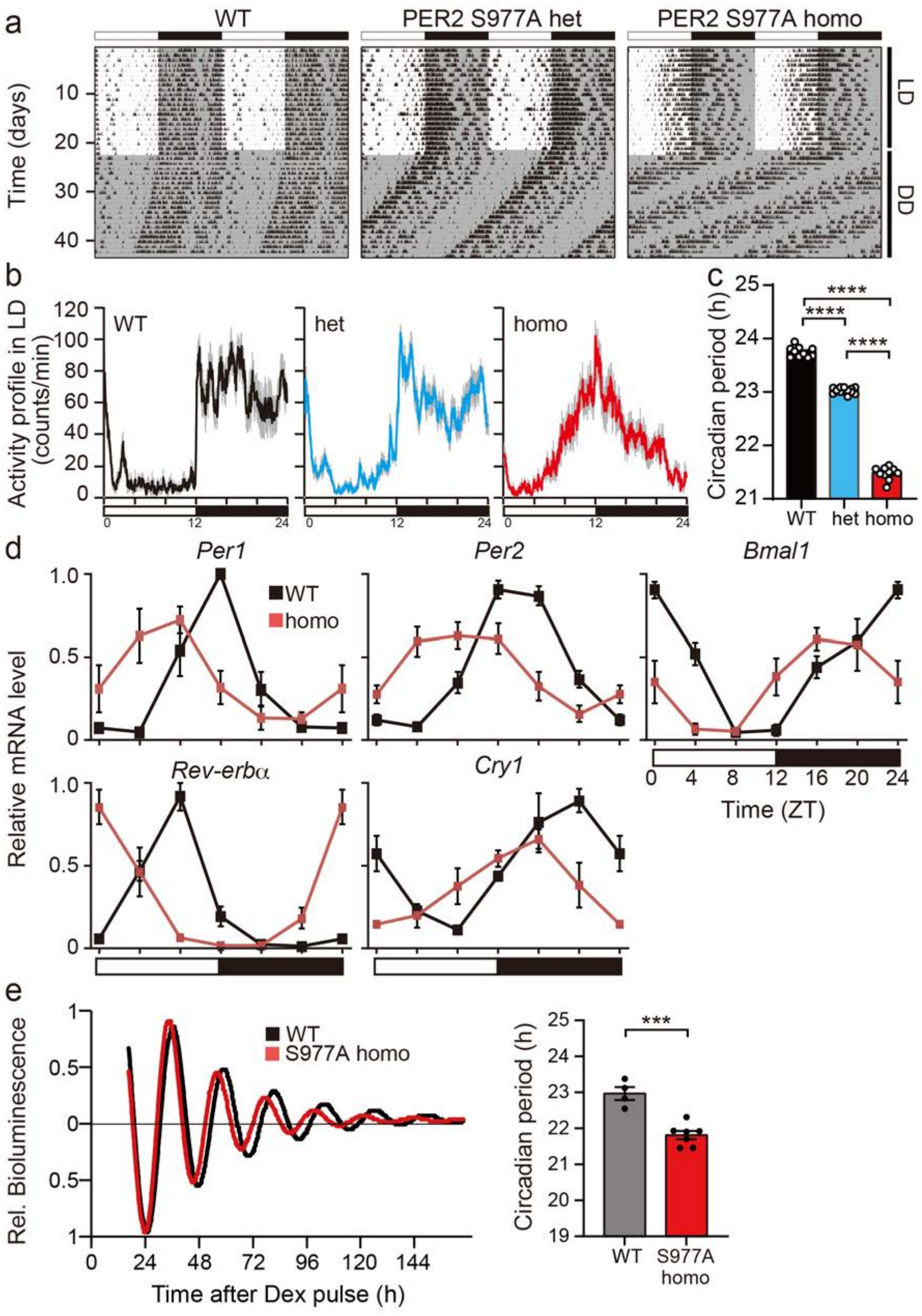
PER2 S977 phosphorylation regulates circadian period *in vivo*. **a**, Representative double-plotted spontaneous locomotor activity rhythms of WT (left), PER2 S977A heterozygous (het, middle), and PER2 S977A homozygous (homo, right) mice. Horizontal white and black bars above each actogram indicate light and dark phases, respectively. **b, c**, Daily activity profiles and quantification of activity phase under 12-h light/12-h dark conditions in WT, PER2 S977A heterozygous, and PER2 S977A homozygous mice. Activity was accumulated in 3-min bins over 7 days. Shading indicates SEM; one-way ANOVA followed by Tukey’s post hoc test; WT, *n* = 10; het, *n*= 14; homo, *n =* 10. \*\*\*\**p* < 0.0001. **d**, Temporal expression profiles of clock-related genes in the liver of WT and PER2 S977A homozygous mice. Relative mRNA levels were measured by RT-qPCR and normalized to β-actin. *Per1, Rev-erbα,* and *Cry1*, *n* = 4; *Per2*, *n* = 6; *Bmal1*, *n* = 7. **e**, Circadian period of MEFs derived from PER2 WT and PER2 S977A mice carrying *Bmal1-Eluc* reporter. Cellular rhythms were recorded after dexamethasone synchronization. Bioluminescence was integrated for 1 min at 15 min intervals and detrended. Quantification of circadian period is shown on the right. Data are mean ± SEM; two-sided unpaired *t*-test; WT, *n* = 4; S977A, *n* = 7; \*\*\**p* = 0.0003.

In studies of human sleep, we identified individuals with familial advanced sleep phase (FASP) who carry mutations in a series of PER2 phosphorylation sites corresponding to mouse PER2 (mPER2) S977, S981, and P982. We report here five individuals (men and women aged 4-67 years) with FASP. A single-nucleotide polymorphism (SNP) at human PER2 (hPER2) P988, corresponding to mPER2 P982, was confirmed in one family member (**Table 1**). The SNP was detected in the family proband. Other individuals in the family were carefully phenotyped using previously published criteria for FASP (capable of falling asleep before 20:30 and waking before 05:30 daily and throughout the year; only one major sleep period per 24-hour day; onset was before 40 years of age; did not develop within 3 months of traumatic brain injury and not maintained by morning stimulant drugs or evening sedatives). This strict criterion has successfully identified multiple autosomal-dominant variants in clock genes, leading to FASP. By this method, four additional family members were identified as FASP (**Table 1**). Because mPER2 P982 is required for phosphorylation of mPER2 S977, the SNP at hPER2 P988 is predicted to abolish phosphorylation of the corresponding residue, hPER2 S984. Hence, these findings strongly suggest that our studies of mPER2 S977 phosphorylation signalling can be applied to human sleep pathologies.

**Table 1.** Phenotype for kindred 9145 with age at participation and BDI score. ASP, advanced sleep phase; BDI, Beck Depression Inventory

| PHENOTYPE | Age at participation | Confirmed genotype | Age | BDI score |
|---|---|---|---|---|
| ASP | 55.7 |  | 55.7 | 13 |
| ASP | 4.4 |  | 4.4 | NA |
| ASP | 36.2 | X | 36.2 | 4 |
| ASP | 67.5 |  | 67.5 | 0 |
| ASP | 33.9 |  | 33.9 | 4 |
| Conventional | 69.3 |  | 69.3 | 8 |
| Conventional | 62.9 |  | 62.9 | 9 |
| Conventional | 36.0 |  | 36.0 | 1 |
| Conventional | 56.4 |  | 56.4 | 16 |
| Conventional | 65.3 |  | 65.3 | 0 |

### PER2 S977A confers resilience-like response to chronic stress

Based on our working hypothesis, we asked whether S977A KI mice exhibit additional behavioural abnormalities associated with mood disorders. The PER2 S977A mice showed no obvious abnormalities in various behavioural tests (light-dark transition test, elevated plus maze test, open field test, and forced swim test) under conventional (stress-free) conditions (**Fig. S8**). Surprisingly, however, in a LH paradigm, which produces depression-related behaviour, S977A mice showed significantly decreased escape latency compared with WT, similar to *mPer2^Brdm1^* mice, suggesting that S977A mice exhibited resilience-like responses to inescapable shock (**Fig. 5a**). This finding gave rise to the fascinating idea that the S977A mouse is not only a novel ASP model but also a novel resilience model for chronic stress.

**Figure 5.**
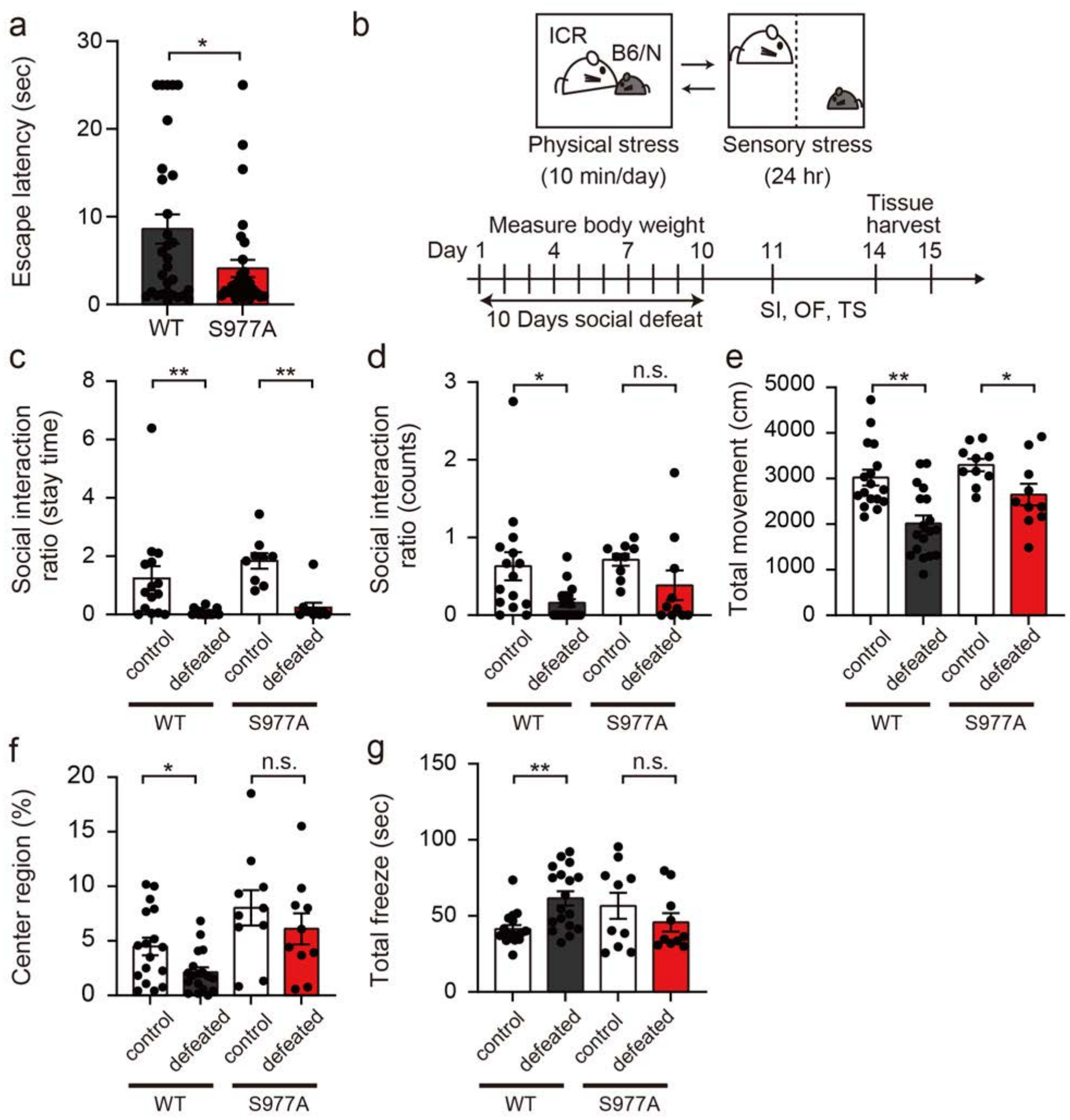
PER2 S977A confers resilience-like responses in chronic stress paradigms. **a**, Effect of the PER2 S977 mutation in the LH paradigm. Average escape latency during 15 escape trials is shown for WT and PER2 S977A mice exposed to inescapable shock. Data are mean ± SEM; two-sided unpaired *t*-test; WT, *n* = 30; S977A, *n* = 32; \**p* = 0.0211. **b**, Schematic of the CSDS paradigm. SI, social interaction test; OF, open field test; TS, tail suspension test. In each defeat session, a subject C57BL/6N mouse was placed in the home cage of an aggressive ICR mouse and exposed to 10 min of physical defeat (physical stress). The mice were then separated by a perforated Plexiglass divider, allowing continued sensory contact (sensory stress). This procedure was repeated for 10 consecutive days. Social interaction behaviour after CSDS, quantified as the social interaction ratio based on time spent in the interaction zone **(c)** and the number of entries into the interaction zone **(d)** during a 2.5-min SI test. WT/control, *n* = 15; WT/defeat: *n* = 18; S977A/control, *n* = 9; S977A/defeat, *n* = 10. Data are mean± SEM; two-sided unpaired *t*-test; **c**, \*\**p* = 0.0044, \*\*\*\**p* < 0.0001; **d**, \**p* = 0.0103, ns, *p* = 0.1455. **e**, Total distance travelled during the 10-min OF test. WT/control, *n*=17; WT/defeat, *n*=18; S977A/control, *n*=10; S977A/defeat, *n*=10. Data are mean ± SEM; two-sided unpaired *t*-test; \*\*\**p* = 0.0003, \**p* = 0.0288. **f,** Percentage of time spent in the centre region during the 10-min OF test. WT/control, *n*=17; WT/defeat: *n*=18; S977A/control, *n* = 10; S977A/defeat, *n* = 10. Data are mean ±SEM; two-sided unpaired *t*-test; \**p* = 0.0147, ns, *p* = 0.3846. **g**, Percentage of immobility during the 6-min TS test. WT/control, *n* = 17; WT/defeat, *n* = 18; S977A/control, *n* = 10; S977A/defeat, *n* = 10. Data are mean± SEM; two-sided unpaired *t*-test; \*\*\**p* = 0.0007, ns, *p* = 0.3159.

To further investigate this idea, WT and S977A KI mice were subjected to chronic social defeat stress (CSDS), a widely used and highly validated stress paradigm that produces depression-related behavioural phenotypes^26^, and subsequently tested using social interaction, open field, and tail suspension tests (**Fig. 5b**). In WT mice, chronic defeat produced clear social avoidance and anxiety-like behaviour in accordance with reported depression model mice (**Fig. 5c-g**). In contrast, in mutants, the effects induced by CSDS were attenuated across the test batteries (**Fig. 5c-g**). After CSDS, S977A mice differed significantly from WT mice across multiple behavioural measures: they showed higher social interaction ratios, greater total locomotion and increased time in the centre region in the open field test, and reduced immobility in the tail suspension test (**Fig. 5c-g**). These results suggest that S977A mice are resilient to chronic social stress, including both direct physical defeat and subsequent sensory exposure. Taken together, we interpret PER2 S977A mice as showing a stress-resilient phenotype associated with genetic prevention of this phosphorylation signal.

### Prefrontal transcriptomes of PER2 S977A mice resemble those of stress-resilience model

To understand the molecular basis of the diverse responses to chronic stress in PER2 S977A KI mice, we performed RNA sequencing (RNA-seq) of the mouse PFC. We prepared RNA from S977A and WT mice and subjected them to RNA-seq (Illumina HiSeq 4000; **Table S1**). We first examined the genome-wide fold change of reads mapped to WT versus S977A (**Fig. 6a, b**). We detected a total of 17,368 genes (FPKM > 1) and identified 3,480 genes as differentially expressed genes (DEGs; FPKM > 3, absolute fold change > 1.2). We then divided them into upregulated (1,792 genes) and downregulated (1,688 genes), as summarized in Fig. 6b (see **Tables S2** and **S3**). Among the upregulated DEGs we identified *Zfp189*, which has been reported as a key driver gene in a network specific to stress resilience^27^. To further characterize the DEG patterns, we performed gene ontology (GO) and enrichment analyses (**Fig. 6c-f**). The DEGs were enriched for several terms of ToppGene Disease analysis related to sleep or mood disorders (**Fig. 6c**), supporting the relevance of the PER2 S977A mutation and subsequent transcriptional changes to these diseases. In the ToppGene Phenotype analysis (**Fig. 6d**), DEGs were enriched for brain function-related terms, such as abnormal synaptic transmission, abnormal brain wave pattern, abnormal nervous system electrophysiology, and abnormal brain morphology. Furthermore, these genes were enriched in the synaptogenesis signalling pathway and GABA receptor signalling pathways in the IPA (Ingenuity Pathway Analysis) Canonical Pathways analysis (**Fig. 6e**), suggesting that the PER2 mutation again influences brain function. IPA analysis for Top Upstream Regulator identified CREB1 (**Fig. 6f**), previously reported as an upstream regulator of *Zfp189*^27^. These data suggest that the PER2 S977A mutation alters transcriptional programmes related to synaptic function, neuronal signalling and stress resilience.

**Figure 6.**
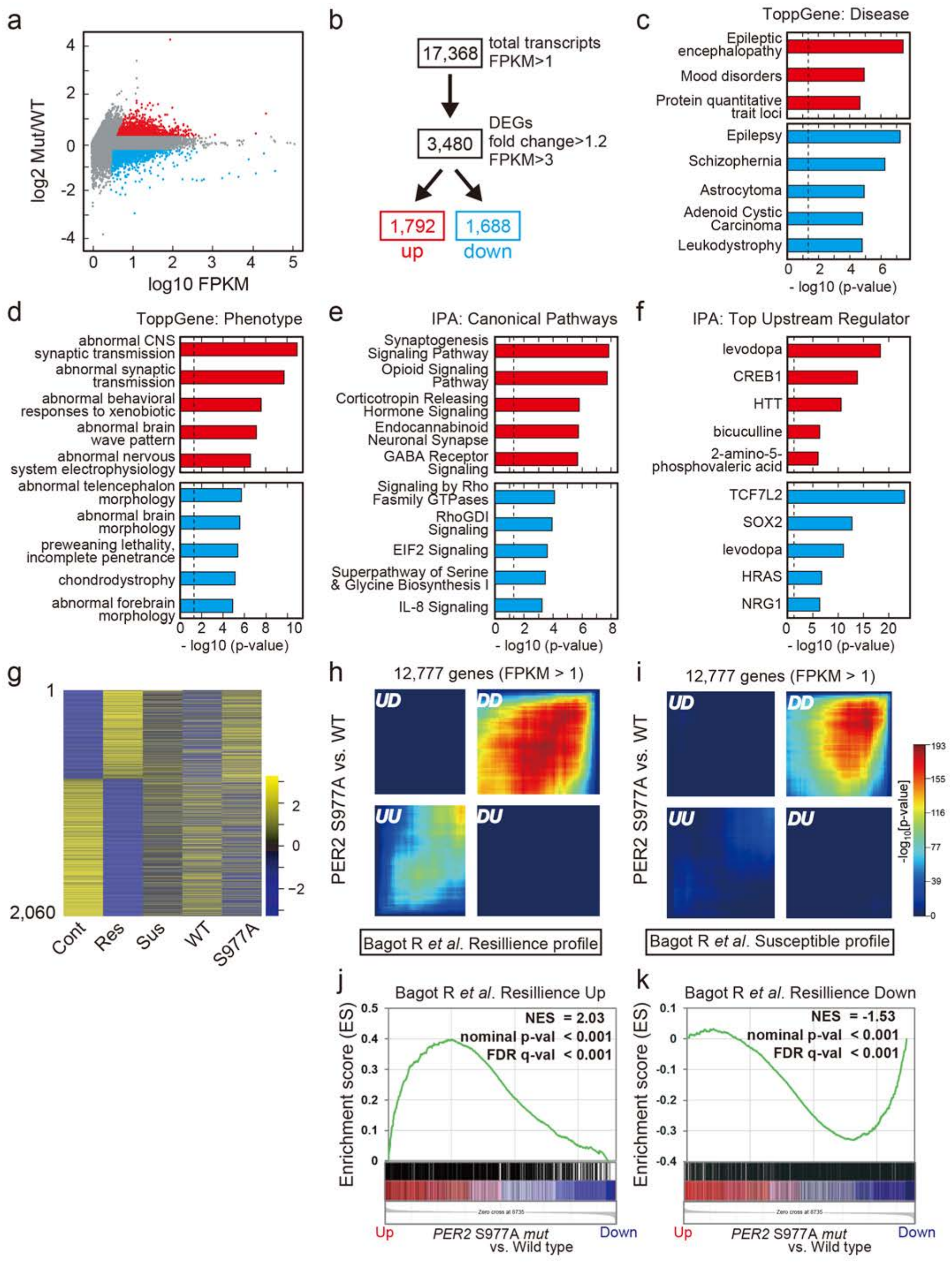
Prefrontal transcriptomes of PER2 S977A mice resemble those of stress-resilient mice. **a**, MA (Mean Average)-plot of RNA-seq data from the PFC of WT and PER2 S977A mice. Each dot represents one gene, the x-axis shows averaged normalized expression and the y-axis shows log2 fold change between PER2 S977A and WT samples. **b**, Schematic of the filtering strategy used to identify DEGs. Genes with FPKM > 3 and an absolute fold change > 1.2 were defined as DEGs and classified as upregulated or downregulated in PER2 S977A mice. **c**, **d**, ToppGene enrichment analysis of DEGs. Disease categories (**c**) and Phenotype categories (**d**) are shown. The top five enriched terms are listed. Red indicates upregulated DEGs, and blue indicates downregulated DEGs. **e**, **f**, Functional analysis using IPA. Canonical Pathways Enrichment Analysis (**e**) and Upstream Regulators Analysis (**f**) are shown. The top five enriched terms or regulators are listed. Red indicates upregulated DEGs, and blue indicates downregulated DEGs. **g**, Heatmaps comparing expression profiles of DEGs across control (Cont), resilient (Res), and susceptible (Sus) mice from a published CSDS dataset, together with WT and PER2 S977A mice from this study. **h**, **i**, RRHO analysis comparing global gene-expression profiles between PER2 S977A mice and resilient (**h**) or susceptible (**i**) mice. The x-axis shows genes ranked by fold change in resilient or susceptible mice relative to control mice, and the y-axis shows genes ranked by fold change in PER2 S977A mice relative to WT mice. **j**, **k**, GSEA of the PER2 S977A expression profile using genes upregulated (**j**) or downregulated (**k**) in resilient mice.

To further evaluate whether phenotypes observed in PER2 S977A KI mice are consistent with those of resilience-type mice at the molecular level, we performed a comparative analysis of gene expression profiles between S977A and previously reported resilience-type mice. For the comparative analysis, we employed the previous RNA-seq data sets of PFC from control, resilient, and susceptible mice 48 hours after CSDS (GSE72343)^28^, because a key gene responsible for stress resilience, *i.e., Zfp189*, was found in these data sets^27^. We identified a total of 12,777 genes as expressed in all samples (FPKM > 1; control, resilience, susceptible, PER2 WT, and PER2 S977A). Among them, we identified 2,060 genes as significant DEGs in resilience versus control (FPKM > 1, *p* < 0.05) and plotted union heatmaps of all DEG expression levels in control, resilience, and susceptible, sorted by the resilience/control ratio. The gene expression profiles of PER2 S977A mice likely more closely resembled those of resilient mice than those of control or susceptible mice (**Fig. 6g**). We further generated ranked lists of 12,777 genes common to our study. We then evaluated the similarity between the two expression profiles using the rank–rank hypergeometric overlap (RRHO) method. We identified a specific overlap of up-regulated genes between resilient and PER2 S977A mice (**Fig. 6h, i**). These observations were further validated by gene set enrichment analysis (GSEA) using DEGs identified in resilient mice (**Fig. 6j, k**). Collectively, the gene expression profiles of PER2 S977A mice resembled those of resilience-type mice. Thus, our data demonstrated that the phosphorylation signal at PER2 S977 regulates both the circadian clock and mood homeostasis (**Fig. S5**).

## Discussion

A long-standing question in the psychiatric literature is why circadian rhythms are linked to mood. In the present study, we have demonstrated that chronic stress induces depression-related behavioural changes associated with activation of GSK3β (**Fig. 1**) and that activated GSK3β regulates the circadian clockwork through PER2 phosphorylation (**Fig. 2**). Through a series of biochemical analyses, we have identified PER2 S977 as a novel GSK3β downstream target site (**Fig. 3**). S977 phosphorylation requires the C-terminal S981/P982 (**Fig. S4**). PER2 S977A KI mice display phenotypes highly similar to those of human ASP, indicating the physiological importance of this phosphorylation signal for the circadian clock (**Fig. 4**). Furthermore, we identified an individual with ASP who carried a SNP at the site corresponding to mPER2 P982 (**Table 1**). Under chronic stress, we observed another striking phenotype, akin to stress resilience, in PER2 S977 mice (**Fig. 5**). Finally, our transcriptome and comparative analysis showed similarities between PER2 S977A and resilience-type mice in gene expression (**Fig. 6**). Thus, we have provided a novel resilience model with a clock variant. To our knowledge, this represents the first genetically defined mouse model in which stress resilience is linked to a specific phosphorylation event in a core clock protein. Taken together, our present study has uncovered a new opportunity to understand the molecular basis of resilience by identifying PER2 S977 phosphorylation signal as a core mediator of the circadian clock and mood regulation (**Fig. S5**). Rather than implicating PER2 broadly in mood-related behaviour, our findings define a specific phosphorylation event on PER2 as a molecular switch that coordinates circadian timing with stress-related behavioural adaptation.

In the context of the GSK3β consensus motif, we found that the residues S981 and P982 of PER2 are required for phosphorylation of S977 (**Fig. S4**). Since S981 is flanked by proline (P982), this priming kinase is strongly suggested to be a proline-directed kinase, such as MAPK or CDK5, which has been reported to be responsible for phosphorylating core clock proteins^29–31^. Interestingly, CDK5 modulates the brain reward system^32,33^ and is consequently linked to psychiatric diseases, including depression^34,35^. Although lithium is widely used as a mood stabilizer, its clinical use is limited by a narrow therapeutic window, inter-individual variability in response and adverse effects. Identifying the priming kinase for S981 phosphorylation may therefore clarify the regulation of PER2 S977 phosphorylation and reveal new entry points for therapeutic intervention.

Understanding the molecular basis of how PER2 phosphorylation regulates mood will require much additional work. PER2 S977 phosphorylation signalling pathway may directly modulate mood regulation in brain regions such as PFC, independently of clock function. PER2 interacts with many proteins, including CREB1^36^. PER2 also inhibits transcription factors other than clock proteins^37^. *Zfp189*, a CREB-regulated gene, is upregulated in the PFC, and gene ontology analysis indicates enhanced transcription of CREB downstream targets, suggesting that the CREB–*Zfp189* pathway may be regulated by PER2 phosphorylation. Since CREB–*Zfp189* signaling has been linked to prefrontal stress-resilience networks^27^, this pathway provides a plausible downstream route. Further study of the signalling pathway will be necessary to identify the downstream effects of PER2 S977 phosphorylation in the brain.

BDI scores (Beck Depression Inventory; psychometric tests for measuring the severity of depression) indicated that individuals carrying the PER2 variant exhibited ASP without clinically apparent depressive symptoms (**Table 1**), although these observations do not establish stress resilience in humans. Several studies have examined the relationship between morningness–eveningness preference (chronotype) and vulnerability to depression. There are many studies demonstrating that individuals with a morning chronotype tend to be resistant to stress, while depressive symptoms are more frequently associated with evening chronotypes^38^. Recent studies using large sample sizes also demonstrated that a morning chronotype is protective against depression and associated with better mental health^39–42^. These findings are consistent with the phenotypes observed in S977A KI mice (ASP-like circadian phenotype and resilience-like responses in stress paradigm), and may provide a framework for interpreting population-level associations between chronotype and vulnerability to mood disorders. In human studies, the genetic background is more variable and generates greater genetic noise, which can obscure potentially significant differences. Therefore, future comparative analysis of human and mouse genetics will be synergistic, combining the strengths of both approaches to test relevance and causality.

In summary, these findings pinpoint the core signalling mechanism underlying mood and circadian regulation and open the possibility of new diagnostic and therapeutic approaches that directly control the GSK3β-PER2 molecular and neural circuitry responsible for the synchronization of clock and mood homeostasis.

## Methods

### Animals

Male Sprague-Dawley rats were housed three per cage and male mice (C57BL/6) were housed five per cage under a 12-h light/12-h dark (LD) cycle with *ad libitum* access to food and water. *Cry1^−/−^* and *Cry2^−/−^* mice^19^ were kindly provided by Dr. Todo (Osaka University). *mPer2^Brdm1^* mice (C57BL/6-Tyrc-Brd)^20^ were obtained from the Jackson Laboratory. *Bmal1-ELuc* mice were generated as previously described^24^. All animal procedures were approved by the Animal Research Committees of Osaka Bioscience Institute, Hiroshima University, RIKEN Brain Science Institute, and Kobe University.

### Mouse embryonic fibroblasts (MEFs)

MEFs were collected by harvesting embryos at E16.5. After removal of the head and visceral organs, the remaining tissues were minced with a razor blade. These pieces were trypsin-dissociated and cultured in 10% Dulbecco’s modified Eagle’s medium (DMEM) at 5% CO2. *Rev-erbα*^−/−^^43^ and GSK3β^−/−^^44^ MEFs were kindly provided by Dr. Schibler and Dr. Woodgett, respectively.

### *In vitro* kinase assay

Recombinant human GSK3β protein (G09-10H; Signal Chem, Richmond, BC, Canada) was used for the *in vitro* kinase assays. cDNA encoding the full-length WT or mutated mPER2 proteins was subcloned into the pGEX6P-1 vector (Qiagen, Venlo, Netherlands). The mPER2 coding sequence was divided into five fragments (F1:1-733 bp, F2:733-1459 bp, F3:1459-2364 bp, F4:1873-2644 bp, F5:2644-3774 bp) and subcloned into the pGEX6P-1 or 6P-2 vectors. These expression constructs were transformed into the BL21 (DE3) *E. coli* expression system (Invitrogen, CA). Kinase reactions were performed for 60 min at 30°C in a buffer containing 50 mM Tris–HCl, pH 7.4, 10 mM MgCl_2,_ 1 mM β-mercaptoethanol, and 50 μM ATP, 200 ng of GST-tagged mPER2 fragments, and 200 ng of recombinant GSK3β. The reactions were terminated by the addition of SDS–PAGE sample buffer, and the resulting samples were electrophoresed in 10% polyacrylamide gels. The phosphorylation signals were detected by immunoblotting using anti-phosphoserine (1:1000) and anti-GST (1:1000) antibodies (Sigma-Aldrich, St Louis, MO, USA). These samples were also stained with Coomassie Brilliant Blue to confirm the molecular sizes of the substrates.

### Immunoblot analysis

The brains of control and LH rats were dissected at each time point (ZT2, 8, 14, and 20) and snap-frozen in liquid nitrogen. The tissues were homogenized in 10 volumes of TNE buffer. The homogenates were centrifuged at 15,000 × *g* for 20 min at 4°C. The protein concentration of the supernatant (sup) fraction was determined by the Bradford method. The samples were separated by SDS-PAGE on 10% polyacrylamide gels and transferred electrophoretically to PVDF membranes. After incubation with the anti-GSK3β antibody (1:5,000) or anti-phospho-GSK3β antibody (1:1,000), the membranes were incubated with horseradish peroxidase-conjugated anti-rabbit IgG (1:5,000) or mouse IgG (1:2,000) antiserum (Cell Signaling Technology) as a secondary antibody. Immunoreactive bands were visualized and quantified with the Odyssey system (LI-COR, NE).

### Site-directed mutagenesis

Site-directed mutagenesis was performed in a single step using polymerase chain reaction (PCR) to replace specific *mPer2* serine residues with alanine or glycine. Mutant plasmids were selected by *Dpn*I digestion of methylated template DNA and verified by Sanger sequencing. The oligonucleotide primers used were 5’-<u>TTCCGCCCTGGGGTGTGTGCA</u> (S253G), 5’-<u>AACCCGTGGGGCAGGAAGATA</u> (S420G), 5’-<u>GGCTCCGGTGGCTATGGGA</u> (S478G), 5’-<u>TCTTCCAGGCCAGAGGCAGTA</u> (S977A), 5’-<u>CTCAGAACGGTGATGCCATCT</u> (S1041G), 5’-<u>ACCTCTGCGCGGCCACTG</u> (S1061A), 5’-<u>CACATCCCAAGGTGGGGCAG</u> (S1091G), 5’-<u>GCAGGCGGTAGTGACACAAGT</u> (S1095G), 5’-<u>TACTTTGGAGGCATTGACTCTTCA</u> (S1107G).

### *In vitro* real-time oscillation monitoring system (IV-ROMS)

The system for monitoring luciferase activity has been previously described^16^ using MEFs derived from *Bmal1-ELuc* mice or NIH3T3 cells. NIH3T3 cells were transfected with *Bmal1*-luc and incubated for 24 h. The medium was exchanged for serum-rich medium (DMEM, supplemented with 50% newborn bovine serum). Two hours later, this medium was replaced with normal culture medium (DMEM, supplemented with 1% fetal bovine serum). In the presence of 0.1 mM luciferin, light emission was measured and integrated over 1 min at 15 min intervals using a photomultiplier tube in a photon detection unit (Hamamatsu Photonics, Hamamatsu, Japan). Phase and period measurements were calculated as in previous studies^16^. Data sets were detrended by subtracting the 24 h running average from the raw data. The maximum differences between the smoothed curves for each cycle (peak and trough) were used to calculate the amplitude of each cycle.

### Construction of *Per2* promoter-*Per2* WT or mutant plasmids

The *mPer2* promoter region (−661) was cloned into the pGL3-Basic vector as described previously45. The luciferase gene site (*Nco*I-*Xba*I) of the pGL3 *Per2*-promoter vector was replaced by an N-terminally c-myc tagged form of *Per2* WT or mutant ORF fragments.

### Generation of PER2 S977A knock-in mice

A genomic fragment of the mouse *Per2* gene containing exons 15–23 was modified using a recombineering approach with the pRED/ET system (Gene Bridges, Heidelberg, Germany). The S977A mutation was introduced by PCR-based site-directed mutagenesis together with a diagnostic *Kpn*I restriction site. A loxP- and FLP recombination target (FRT)-flanked neo gene under the control of the phosphoglycerate kinase gene (PGK) promoter was inserted into the middle of the intron between exons 18 and 19 as a positive selection marker. At the 3’ end of the targeting vector, the diphtheria toxin A fragment gene (DT-A) driven by the MC1 promoter was added as a negative selection marker.

The targeting construct (Fig. S6) was electroporated into TT2 embryonic stem (ES) cells. The targeted ES cell clones were isolated and microinjected into ICR 8-cell-stage embryos to generate chimeric mice, and the resulting chimeric males were mated with C57BL/6N females. Germ-line transmission was verified by PCR as well as Southern blotting of tail DNA. To delete the neo gene, the heterozygous animals were crossed with CAG-FLPe transgenic mice. For behavioural analysis and molecular characterization, F0 chimeric mice were backcrossed on the C57BL/6N background for more than eight generations. Heterozygous offspring were intercrossed to produce homozygous mutant animals and their littermate controls.

### Locomotor activity analysis

Locomotor activity rhythms were measured as previously reported^16,46^. After entrainment to LD, mice or rats were placed into individual cages equipped with an infrared locomotor recording apparatus (Biotex, Kyoto, Japan) and monitored for activity rhythms under LD. After two weeks, mice or rats were housed in constant darkness (DD), and their locomotor activity continued to be monitored by storing activity in 1 min bins. The double-plot actograms were produced on ClockLab (Actimetrics, IL). We used the χ^2^ periodogram to estimate free-running periods.

### Chronic lithium treatment

Rats and mice were randomly divided into two groups. The control group received water (control), and the test group received 20 mM LiCl in their drinking water (Fig. 1c) or 0.15% Li2CO3 on their food pellets (Fig. 2b, c). The lithium levels in the serum were measured and their average concentration was 0.46 ± 0.11 mEq/L.

### Learned helplessness (LH)

LH was induced using inescapable shock (IS) conditioning followed by escape test (ET) trials. On days 1 and 2, rats were subjected to IS conditioning (0.5 mA, 10-sec durations, 180 trials) in a Plexiglas chamber (460W × 200D × 180H; Muromachi, Tokyo, Japan) equipped with a grid floor consisting of stainless-steel bars. Each trial was performed with an interval of 1-5 sec. These subjects were again administered IS on days 7 and 8. Controls were placed in the same chambers for 45 min, but were not subjected to IS. On day 9, all rats were evaluated using ETs (0.5 mA, 3-sec durations, 15 trials). Each trial was performed with an interval of 30 sec. All treatments were performed under DD.

The IS was performed at random during 10:00 - 20:00 (local time). In this ET, rats received foot shocks in only one of two chambers. The subjects could escape the shock by jumping into another chamber. The conditioned rats were divided into two groups based on their escapable latencies. Failures to escape were counted as the operational measure of LH. Rats that made 5 or fewer successful escapes were operationally categorized as LH. Rats that made 6 or more successful escapes were operationally categorized as non-learned helplessness (Non-LH). The locomotor activity of all rats was monitored for 4 weeks. After 4 weeks, all animals were subjected to additional ETs.

The LH test in mice was performed according to the published procedure^23^. Briefly, on days 1 and 2, mice received IS (120 times of electric foot shocks through the grid floor, 0.4 mA, 5 sec duration) in a Plexiglas chamber (140W × 100D × 150H; Muromachi, Tokyo, Japan). IS was provided randomly for approximately 1 hr, with intershock intervals of 25-30 sec. No-IS control animals were placed in the same chambers for 1 hr but did not receive foot shocks. On day 3, mice were placed in the shuttle box for the ET. The ET had 15 consecutive escape trials. One compartment with mice had the electric shock, whereas the other did not. When mice moved to the opposite compartment, the electric shock was canceled, and the escape latency was recorded. Unless mice moved to the non-shocked compartment within 25 sec, the trial was terminated and defined as “failure”. We classified the state as LH (more than 5 failures) or Non-LH (the others), and then calculated the generation ratio for each state.

### Chronic Social defeat stress (CSDS)

CSDS was performed as previously described with minor modifications^47^ (Fig. 5b). We first selected male ICR mice based on their aggressiveness toward a novel male C57BL/6N mouse, and then subjected them to 3 min of daily exposure for 3 days. Aggressiveness was assessed by the latency and frequency of attacks during the observation period, and only ICR mice with stable aggression were used as aggressor mice. 8- to 10-week-old male C57BL/6N mice were divided into two groups. A mouse in the chronic stress group was transferred to the home cage of a male aggressor ICR mouse and received aggression for 10 min daily for 10 consecutive days. After each 10 min bout of social defeat, stressed mice were returned to their home cages and left undisturbed until the next stress exposure or the social interaction test. A mouse in the control group was transferred to a novel empty cage without an ICR mouse aggressor.

### Social interaction test

The social interaction test was performed on the day after repeated social defeat (day 11), as described previously, with minor modifications^47–49^. Each subject mouse explores the test arena (50 x 50 cm) with a wire mesh cage (10 x 6.5 cm). The social interaction test consists of two 150-sec phases, either with or without the aggressor mouse (target) present in the interaction zone. During the first phase, the time spent in the interaction zone was measured without a target. In the second phase, the time spent in the interaction zone with the target was measured. Mouse behaviours were video-monitored and analyzed using TimeOFCR4 (O’Hara & Co.). Social interaction ratio was calculated as “Time spent in the interaction zone with target/Time spent in the interaction zone without target.” Mice with a social interaction ratio below 1.0 were classified as susceptible.

### Open field test

Each mouse was placed in the corner of the open field apparatus (40 × 40 × 30 cm; Accuscan Instruments), which consists of a white plastic floor and a transparent Plexiglas wall. The apparatus was illuminated at 100 lux. Total distance traveled (cm), vertical activity, time spent in the center area (20 × 20 cm), and beam-break counts for stereotyped behaviours were recorded. Immediately after the mice were placed in the arena, their behaviour was recorded for 10 min.

### Tail suspension test

The tail suspension test was performed for 10 min. Mice were suspended 30 cm above the floor of a white plastic chamber (31 × 41 × 41 cm; O’HARA & Co.), and the behaviour was recorded over a 10-min test period. Immobility was assessed using the application program. Data acquisition and analysis were performed automatically using ImageTS software.

### Real-time quantitative PCR (RT-qPCR)

Mouse livers were harvested, and total RNA was extracted using TRIzol Reagent (Molecular Research Center) according to the manufacturer’s instructions. Reverse transcription reactions were performed with SuperScript IV reverse transcriptase (Thermo Fisher Scientific) in 20 μl total volume containing 1 μg of RNA. To quantify mRNA levels, we used the primer sequence shown below. qPCR reactions were carried out in 25 μl total volume using SYBR Green Master Mix (Thermo Fisher Scientific), 5 ng of cDNA sample, and 0.3 μM designed primers. Amplification was performed by Step One Plus (Applied Biosystem) under the following cycling conditions: 50°C for 2 min, 95°C for 10 min; 95°C for 15 s, 60°C for 1 min (40 cycles). qPCR reactions were performed in triplicate for 5 independent samples. Data were evaluated by the delta-delta Ct method, and β-actin was measured as an internal control. Primers were synthesized by Sigma-Aldrich with the following sequences:

PER2_F: CGCCTAGAATCCCTCCTGAGA
PER2_R: CCACCGGCCTGTAGGATCT
PER1_F: GAAAGAAACCTCTGGCTGTTCCT
PER1_R: GCTGACGACGGATCTTTCTTG
BMAL1b_F: GCAGTGCCACTGACTACCAAGA
BMAL1b_R: TCCTGGACATTGCATTGCAT
REV-ERB_F: CGTTCGCATCAATCGCAACC
REV-ERB_R: GATGTGGAGTAGGTGAGGTC
CRY1_RT_int_F: CCCAGGCTTTTCAAGGAATGGAACA
CRY1_RT_int_R: TCTCATCATGGTCATCAGACAGAGG
β – ACTIN_F: CGTGCGTGACATCAAAGAGAA
β – ACTIN_R: TGGATGCCACAGGATTCCAT

### RNA-seq analysis

The PFC from 8-week-old male mice was isolated at ZT=14 under LD conditions. For RNA-seq experiments, we prepared total RNA from mouse PFC using TRIzol reagent and the RNeasy Mini Kit (Qiagen) with two biological replicates, following the manufacturer’s protocol. 500 ng of RNA samples were subjected to Ribo-Zero rRNA Removal Kit (Illumina) for rRNA depletion, and libraries were prepared using the TruSeq RNA Sample Preparation Kit v2 (Illumina), according to the manufacturer’s instructions. The multiplexed libraries were sequenced on a HiSeq 4000 sequencer (Illumina) for single-end 50 bp.

The mouse genome sequence was downloaded from UCSC Genome Browser (mm10, http://genome.ucsc.edu/). The gene model annotation (GRCm38) was taken from Ensembl (release 95, http://www.ensembl.org/). Reads were mapped to the mouse genome using HISAT2 v2.1.0 with the following parameters: “-p 4 --dta -q -x”.^50^ The expression level of each gene was quantified as fragments per kilobase of exon per million fragments (FPKM) by using both StringTie (v1.3.4) with parameter setting of “-e -G”^51^ and Ballgown (v2.12.0) with default parameters^52^. A total of 12,777 genes were defined as “expressed” if the FPKM values of each sample were greater than 1. We identified 2,060 genes as significant DEGs in resilience as compared to control (*p* < 0.05) and plotted heatmaps by sorting with a ratio of resilience to control using heatmap2 in the gplots package of R.

### Gene ontology analysis

The overrepresented disease and phenotype annotations were explored using the ToppGene analysis tool. The DEGs (upregulated and downregulated) were separately imported and analyzed for enriched ontological terms related to diseases and phenotypes with default settings. The top terms (up to five for each direction) were listed with their corresponding -Log10 (p-value).

### Functional analysis by Ingenuity Pathway Analysis (IPA)

The IPA software was used to validate the functional associations observed in the ToppGene analysis and to further investigate potential upstream regulators in the PER2 S977A mice transcriptome. The DEGs (upregulated and downregulated) were imported separately and analyzed using the *Core Analysis* function with default parameters. Results for “Canonical Pathways” and “Upstream Regulators Analysis” were reported, highlighting the top terms (up to five for each direction) along with their corresponding -Log10 (p-value).

### Rank-rank hypergeometric overlap (RRHO)

To assess similarities in global gene expression profiles between two ranked gene lists with statistical values, we ranked genes by -log2 (fold change) × effect size, with effect size set to 1 for upregulated genes and −1 for downregulated genes. We then extracted the non-redundant genes from both studies. The resulting lists were imported into the *RRHO2* package in R, and their correlation was visualized using the default settings.

### Gene sets enrichment analysis (GSEA)

To evaluate directional enrichment of resilient-dependent signatures in PER2 S977A mice, we extracted DEGs in resilient mice (versus control mice) based on criteria of FPKM >1 and p-value < 0.05. The upregulated and downregulated genes were then applied separately to GSEA to assess directional correlation, using the *GSEAPreranked* mode with default settings.

### Statistical analysis

All data are presented as the means ± standard errors of the mean (SEM). Data were analysed using two-sided unpaired t-tests, one-way ANOVA followed by Tukey’s post hoc test, or two-way ANOVA followed by Bonferroni’s multiple-comparison test, as appropriate. Statistical analyses were performed using GraphPad Prism 10 (GraphPad Software). P values of 0.05 were considered statistically significant.

## Acknowledgments

We thank A. Watanabe, T. Yoshikawa, S. Morinobu, M. Yamazaki, S. Kurosaka, M. Mito, Y. Shichino, and all of the technicians of the Takumi laboratory for their technical assistance. We also acknowledge J. Semba, T. Todo, U. Schibler, Y. Nakajima, and J. Woodgett for their providing experimental equipment and biological materials. This work was supported by Japan Society for the Promotion of Science (JSPS) and Ministry of Education, Culture, Sports, Science, and Technology, grants-in-Aid for Scientific Research, KAKENHI 21390066, 25242077, 16H06316, 16H06463, 21H04813, 21K19351, 23KK0132, 24H00620, 24H01241, 24K22036; Japan Agency for Medical Research and Development (AMED), JP21wm0425011; Japan Science and Technology Agency (JST) under Grant Number JPMJPF2018, JPMJMS2299, JPMJMS229B; Intramural Research Grant (6-9) for Neurological and Psychiatric Disorders of NCNP; SENSHIN Medical Research Foundation, The Naito Foundation, and Takeda Science Foundation.

## Author contributions

Conceptualization: TTakumi; Formal Analysis: KTorigata, YA; Investigation: ATH, YY, KI, TS, KTamada, FH, HO, MN, AF, LA; Resources: TTachibana, SM, YK, MA; Writing-Original Draft: ATH, YY, KI; Writing-Review & Editing: TS, KTamada, JM, LA, LJP, TTakumi; Visualization: ATH, YY, KI, TS, LA; Supervision: KS, SI, YF, YHF, LJP, TTakumi; Project Administration: TTakumi; Funding Acquisition: TTakumi. ATH, YY, KI, and TS contributed equally and share first authorship. The order of these co-first authors reflects the chronological sequence of their contributions to this study and share first authorship.

## Methods

### *In vitro* kinase assay

The full-length GSK3β, PER2, BMAL1, CLOCK, NPAS2, REV-ERBα, CRY1 or CRY2 were subcloned into the pGEX6P-1 or pGEX6P-2 vector (Qiagen, Venlo, Netherlands). These expression constructs were transformed into the BL21 (DE3) *E. coli* expression system (Invitrogen, CA). GST-tagged GSK3β was cleaved using PreScission protease. Kinase reactions were performed for 60 min at 30°C in a buffer containing 50 mM Tris–HCl, pH 7.4, 10 mM MgCl_2,_ 1 mM β-mercaptoethanol, 40 μm ATP, and 92.5 Bq/pmol [γ-^32^P]ATP, 200 ng of GST-tagged clock protein, and 200 ng of GSK3β. The reactions were terminated by the addition of SDS–PAGE sample buffer, and the resulting samples were electrophoresed in 8% polyacrylamide gels. The incorporation of radioactive phosphate was detected with a BAS 8000 image analyzer (Fujifilm). These samples were also stained with Coomassie Brilliant Blue to confirm the molecular size of the substrates.

### *In vitro* pull-down assay

GST-fusion proteins containing GSK3β, PER2, BMAL1, CLOCK, NPAS2, REV-ERBα, CRY1 or CRY2 were produced as described for the *in vitro* kinase assay. GST-tagged GSK3β was cleaved using PreScission protease. GST-fusion proteins were immobilized on glutathione Sepharose 4B beads (GE Healthcare) and incubated with GSK3β protein. The beads were washed three times with TNE buffer containing 20 mM Tris–HCl, pH 7.4, 1 mM EDTA, 150 mM NaCl, 1% Nonidet P-40, 5% glycerol, 5 mM β-mercaptoethanol, 10 μg/ml aprotinin, 10 μg/ml leupeptin, and 1 mM phenylmethylsulfonyl fluoride. Bound proteins were eluted in SDS sample buffer and analysed by immunoblotting.

### Site-directed mutagenesis

For **Figure S4d**, site-directed mutagenesis was performed in a single step by PCR to replace specific mPER2 Ser residues with alanine or glycine. Mutated DNA was identified by *DpnI* selection for hemimethylated DNA, and we checked the sequences. mPER2 S981A, S977A+S981A and P982L mutations were introduced. The oligonucleotide primers used were 5’-CTTCCAGTCCAGAGGATCCGCTCCCCTACAACTTAACC (S981A), 5’-CCCACCGCTCTTCCAGGCTCGAGGCAGTGCTCCCCTACAACTTAACC (S977A + S981A), 5’-CAGTCCAGAGGCAGTAGTCTCCTACAACTTAACCTGCTTG (P982L).

### Generation of HeLa hPER2 stably expressing cells

hPER2-His insert was cloned into the pLenti6TR vector using *Xba*I and *Sac*II restriction sites. For lentiviral production, Lenti-X293T cells were seeded in 10-cm dishes and transfected with the pLenti6TR-hPER2-His construct, along with the ViraPower™ Lentiviral Packaging Mix (JPG0035, Invitrogen), using Lipofectamine 2000, according to the manufacturer’s instructions. The following day, the culture medium was replaced. After 48 hours, 8 ml of the supernatant was collected, filtered through a 0.45 µm filter, and stored at −80°C. HeLa cells were seeded in 10 cm dishes and transduced with 0.5 ml of the lentiviral supernatant. After 48 hours, blasticidin was added to a final concentration of 10 µg/ml for selection. The cells were treated with Blasticidin S Hydrochloride (029-18701, FUJIFILM WAKO Pure Chemical Corporation) for 10 days, after which colonies were picked. Samples were analyzed by immunoblotting for PER2, and the colony with the highest PER2 expression was selected.

### Immunoblot analysis

COS-7 cells were maintained in DMEM supplemented with 10% fetal bovine serum. Cells were transfected with expression vectors encoding mPER1–3, mGSK3β, mBMAL1, mCLOCK, mNPAS2, mREV-ERBα, mCRY1 or mCRY2 using Lipofectamine 2000 or 3000 (Invitrogen) according to the manufacturer’s instructions. Transfected cells were lysed in TNE buffer. Mouse tissues were excised, snap-frozen in liquid nitrogen and homogenized in 10 volumes of TNE buffer. Homogenates were centrifuged at 15,000 × g for 20 min at 4 °C, and protein concentrations in the supernatant fractions were determined using the Bradford assay. For immunoprecipitation, tissue or cell lysates were incubated for 2 hr at 4 °C with antibodies against CRY1 (ABNOVA, Taipei City, Taiwan), CRY2 (Alpha Diagnostic, TX), PER2, BMAL1^1^, REV-ERBα (Cell Signaling Technology), CLOCK, NPAS2 or GSK3β bound to protein A–Sepharose beads. Immunoprecipitates were washed three times with TNE buffer and resuspended in SDS sample buffer. For the GSK3β inhibition experiment (**Fig. S4b**), HeLa cells stably expressing hPER2 were treated with CHIR99021 (18764-44, Nacalai tesque) or SB216763 (CS-0139, Chemscene LLC.), and cells were collected 24–48 hr post-treatment.

Samples were separated by SDS–PAGE on 8% polyacrylamide gels and transferred to PVDF membranes. Membranes were incubated with primary antibodies, followed by horseradish peroxidase-conjugated secondary antibodies. Immunoreactive bands were visualized and quantified using an Odyssey imaging system (LI-COR, NE). For **Figure S4b, d**, to detect protein signals or phosphorylation signals, the automated capillary-based immunoassay (Simple Western system) was performed using the 12–230 kDa separation capillary kit and chemiluminescence modules (ProteinSimple, San Jose, CA, USA). Experiments were conducted according to the manufacturer’s instructions in the Jess system, and the chemiluminescence signal was determined in the Compass software (ProteinSimple). Target proteins were detected using an HRP-labeled secondary antibody and a chemiluminescent substrate (ProteinSimple). The data were analyzed using Compass software (ProteinSimple).

### Antibody

Rabbit polyclonal antibodies against PER2 were raised against a glutathione S-transferase (GST) fusion protein containing the amino terminus of PER2 (amino acids 1–99; Immuno-Biological Laboratories, Fujioka, Japan). Antisera were purified using GST and GST–PER2 affinity columns.

To detect PER2 phosphorylated at Ser977, two antibodies, r3B3 and R2-47, were generated. The r3B3 antibody was used for **Figure S4a**. Rat monoclonal antibodies against phosphorylated PER2 were generated using a previously established method^2^. A synthetic peptide corresponding to mouse PER2 residues 968–986 and containing phosphorylated Ser977, mPER2(968–986)-pS977, was conjugated to keyhole limpet haemocyanin and used as the antigen. The corresponding non-phosphorylated peptide was also synthesized. A 10-week-old female WKY/Izm rat (SLC, Shizuoka, Japan) was immunized with the KLH-conjugated phospho-peptide. After immunization, lymph node cells were isolated and fused with mouse myeloma cells to generate hybridomas. Hybridoma supernatants were screened by ELISA using phosphorylated and non-phosphorylated peptides immobilized on plates. Clones showing selective reactivity to the phosphorylated peptide were identified, and clone r3B3 was selected for further characterization. Specificity was validated by western blotting and by loss of signal after λ phosphatase treatment.

To detect endogenous phospho-PER2 in vivo, the R2-47 monoclonal antibody against PER2 phosphorylated at Ser977 was generated and used in all experiments except those shown in **Figure S4a**. A synthetic 16-amino-acid peptide corresponding to mouse PER2 residues 971–988 and phosphorylated at Ser977 and Ser981 was conjugated to KLH and used as the immunogen. Guinea pigs were immunized intraperitoneally with the phospho-peptide emulsified in complete Freund’s adjuvant and boosted six times at 2-week intervals. Antibody-producing lymph node cells were isolated by fluorescence-activated cell sorting. Antiserum titres were measured by ELISA using the phospho-peptide.

In immunoblot analysis, the following antibodies were used: CLSP3 anti-CLOCK mAb (MBL), BIBH2 anti-BMAL1 mAb (MBL), anti-PER2 (ADI), anti-REV-ERBα (MBL), anti-CRY1 (MBL), anti-NPAS2, anti-CRY2 (Santa Cruz Biotechnology), and anti-His (Invitrogen). The bound primary antibodies were detected by horseradish peroxidase-conjugated anti-rabbit, anti-mouse (Kirkegaard & Perry Laboratories), or anti-guinea pig (Cell Signaling Technology) IgG antibody.

### Chronic unpredictable stress (CUS)

CUS experiments were performed as previously described with minor modifications^3^. Male mice were 8 weeks old at the start of the experiment and were group-housed, four mice per cage, throughout the CUS protocol except during restraint, forced swim, tail suspension and sucrose or water consumption tests. Mice were transferred to new cages and exposed to stressors in a behavioural testing area outside the colony room. After each stress exposure, animals were returned to their home cages. The stressor schedule is shown in Fig. S1a. Three stressors were applied daily: one in the morning, one in the afternoon and one overnight.

Sucrose and water consumption were evaluated after 13 and 14 days of CUS exposure, respectively. Before the sucrose preference test, mice were habituated to a 1% w/v sucrose solution for 2 days and subjected to water restriction to reduce neophobia during testing. On the test day, each mouse was given access to 1% sucrose solution in its home cage for 1 hr in the absence of cage mates. Cage mates were temporarily group-housed in a clean cage in the colony room. Total sucrose consumption was normalized to body weight. Control animals were not exposed to CUS but underwent the same habituation and water-restriction procedures.

To assess phosphorylation levels of GSK3β, PFC was dissected after CUS. Tissues were collected 3 days after the end of CUS to minimize the acute effects of light-related stressors included in the CUS protocol. Five mice were used at each time point, ZT2, ZT8, ZT14 and ZT20. Dissected tissues were immediately frozen in liquid nitrogen and stored at −80 °C until immunoblot analysis.

## Legends for Supplementary figures and tables

**Figure S1.**
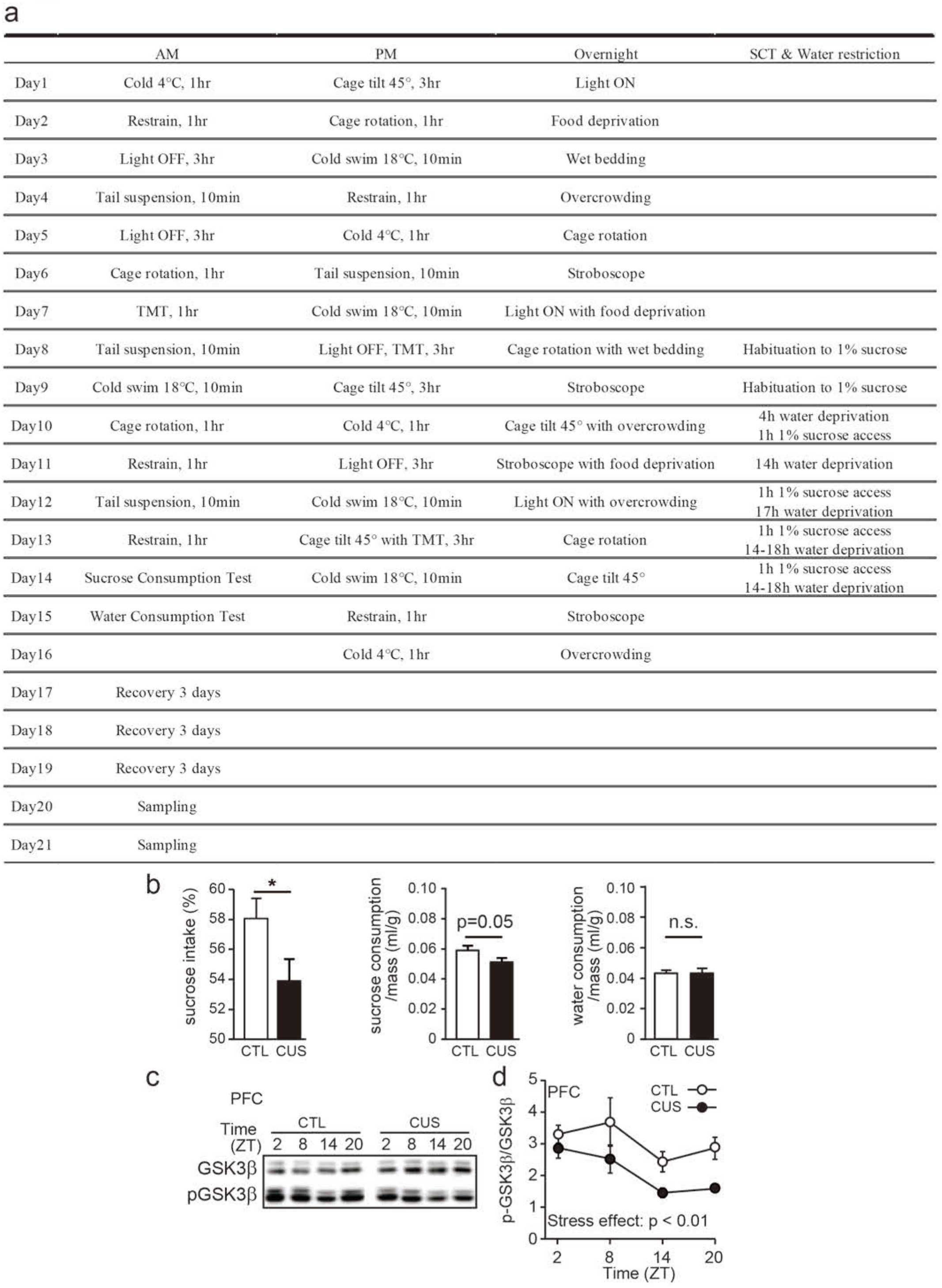
Chronic unpredictable stress (CUS) induces depression-related behaviour and downregulates GSK3β phosphorylation. **a**, Schedule of stressors used in the CUS paradigm. **b**, Sucrose preference, sucrose consumption normalized to body weight, and total water consumption normalized to body weight in control and CUS-exposed mice. Data are mean ± SEM; two-sided unpaired t-test. \**p* = 0.0444. **c**, Representative immunoblots showing phosphorylated and total GSK3β levels in the PFC. **d**, Quantification of the pGSK3β/GSK3β ratio. ZT, Zeitgeber time. Data are mean ± SEM; two-way ANOVA followed by Scheffe’s *F*-test; *n* = 3; \**p* < 0.05.

**Figure S2.**
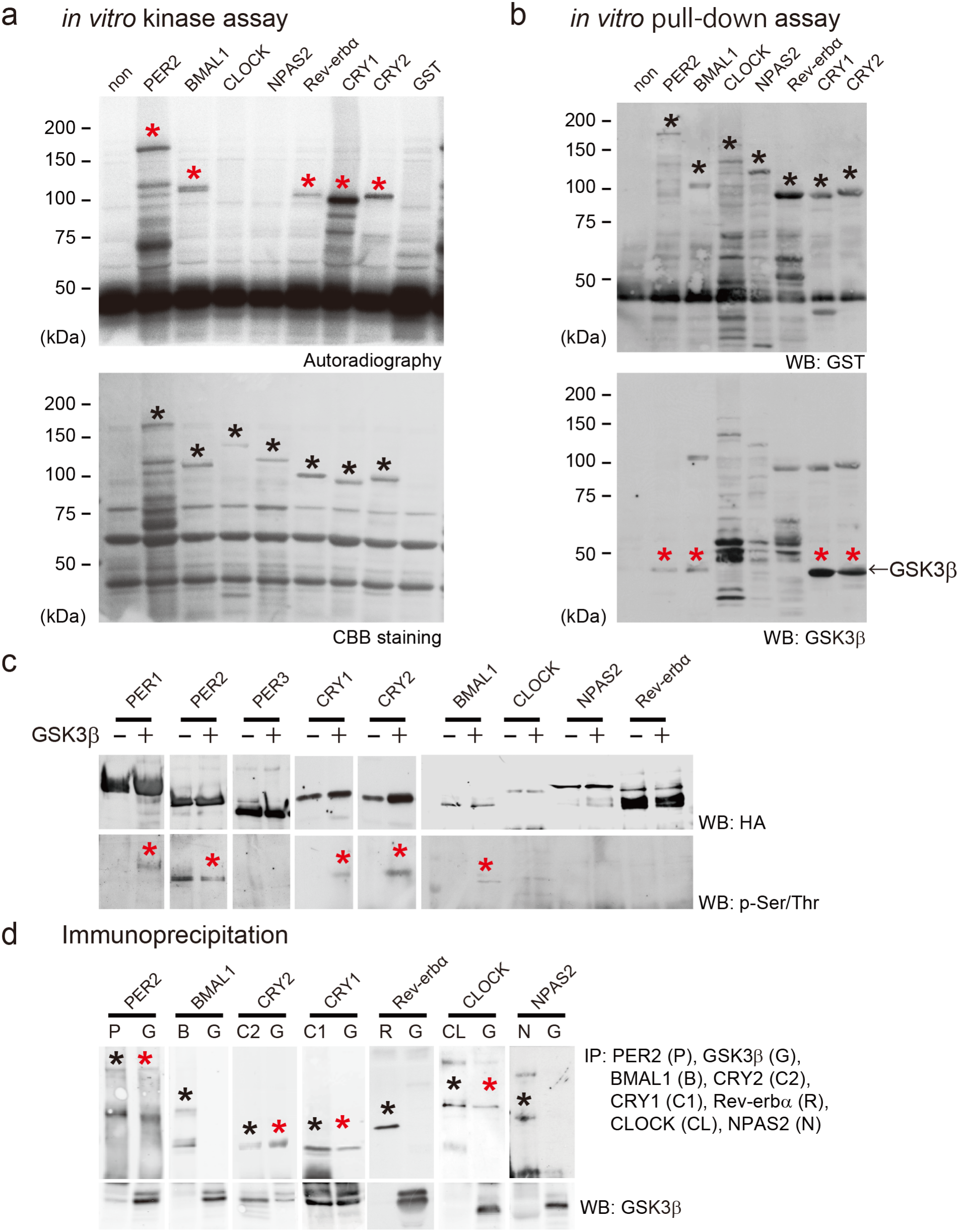
Clock proteins are candidate targets of GSK3β. **a**, *In vitro* kinase assay showing phosphorylation of PER2, BMAL1, REV-ERBα, CRY1, and CRY2 by GSK3β. Autoradiographic signals are shown in the upper panel, and Coomassie Brilliant Blue staining is shown in the lower panel. Phosphorylated bands are marked with red asterisks, and GST-fusion proteins are indicated by black asterisks. **b**, *In vitro* pull-down assay using GST-fusion clock proteins. PER2, BMAL1, CRY1, and CRY2 interacted with GSK3β. The upper panel shows immunoblotting with an anti-GST antibody, and the lower panel shows immunoblotting with an anti-GSK3β antibody. GST-fusion proteins are indicated by black asterisks, and GSK3β bound to GST-fusion proteins is indicated by red asterisks. **c**, Co-transfection of clock genes with GSK3β in COS-7 cells. HA-tagged PER1, PER2, CRY1, CRY2, and BMAL1 were phosphorylated in the presence of GSK3β. Phosphorylated bands detected with an anti-phosphoserine/threonine antibody are marked with red asterisks. **d**, Mouse brain lysates were immunoprecipitated with antibodies against GSK3β or the indicated clock proteins and analysed by immunoblotting. Immunoprecipitated clock proteins are indicated by black asterisks, and co-immunoprecipitated GSK3β is indicated by red asterisks.

**Figure S3.**
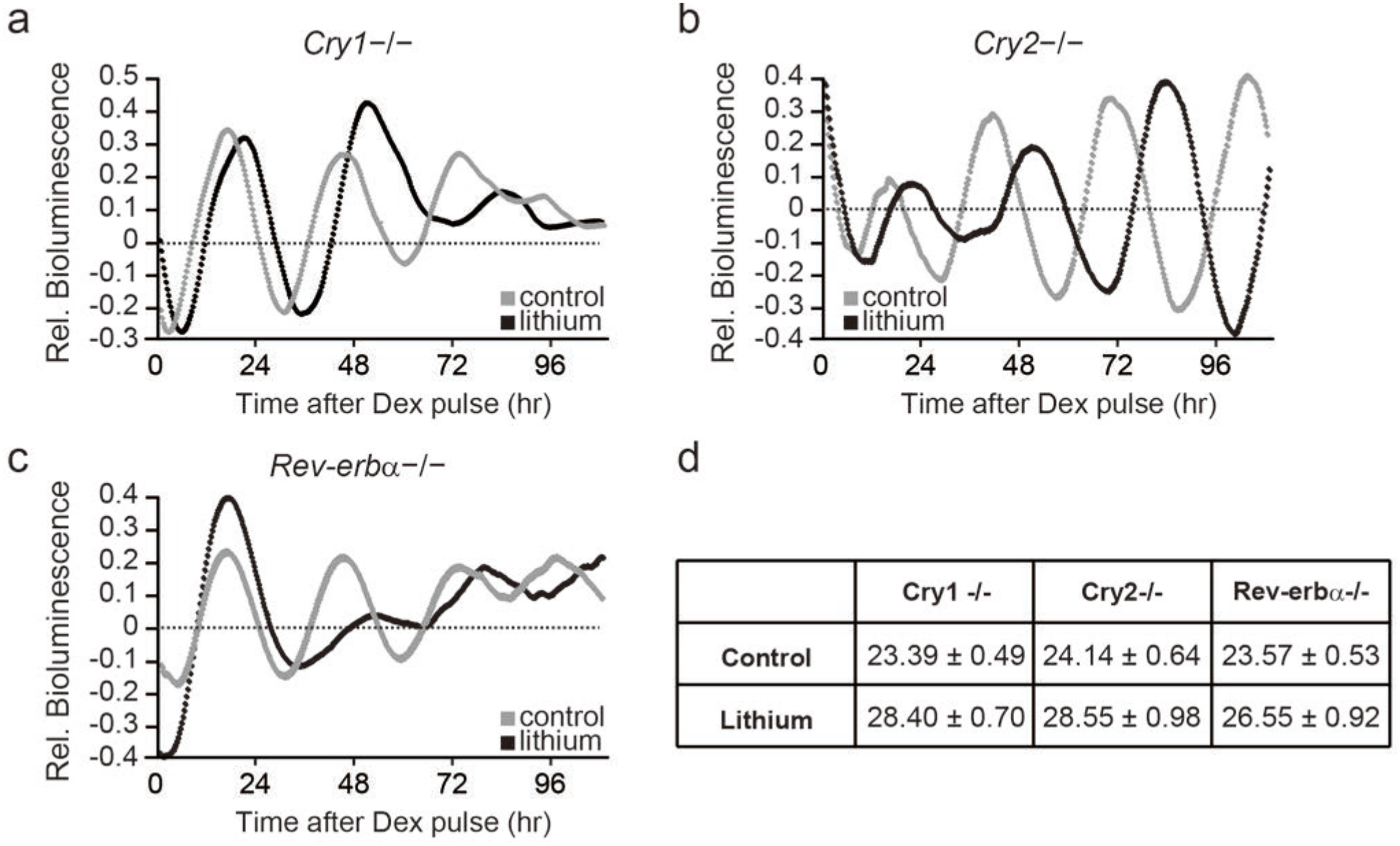
Lithium lengthens cellular circadian periods in Cry1-, Cry2- and Rev-erbα-deficient MEFs. **a-c**, Effects of lithium treatment on cellular circadian periods monitored using an *in vitro* bioluminescence recording system. Cellular rhythms were recorded from *Bmal1-ELuc* transcriptional oscillations in *Cry1*^−/−^ (**a**), *Cry2*^−/−^ (**b**), and *Rev-erb*^−/−^ (**c**) MEFs with or without 20 mM LiCl after dexamethasone synchronization. Bioluminescence was integrated for 1 min at 15-min intervals and detrended. Representative traces from three independent experiments are shown. **d**, Quantification of lithium-induced changes in period length. Data are mean ± SEM.

**Figure S4.**
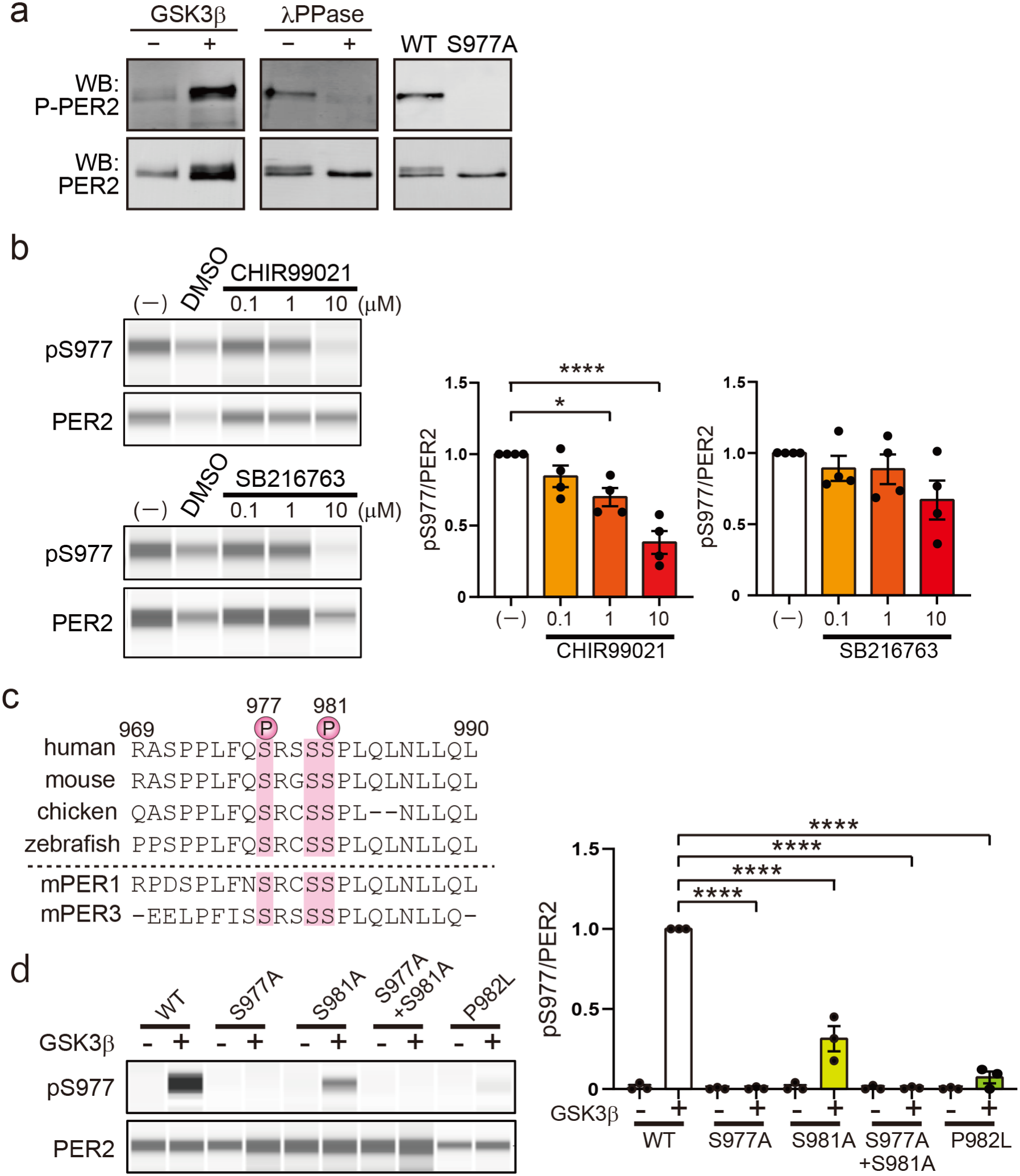
Characterization of PER2 S977 phosphorylation. **a**, Immunoblot analysis of PER2 S977 phosphorylation in transiently transfected cells. COS-7 cells were transfected with Myc-tagged PER2 with or without GSK3β. Total plasmid DNA was adjusted using an empty vector. Cell lysates were treated with or without λ protein phosphatase, or prepared from cells expressing WT PER2 or PER2 S977A together with GSK3β. **b**, Effects of GSK3β inhibitors on PER2 S977 phosphorylation. HeLa cells stably expressing hPER2 were treated with CHIR99021 or SB216763 and analysed by immunoblotting using anti-pS977 and total PER2 antibodies. Data are mean ± SEM; one-way ANOVA followed by Tukey’s post hoc test; *n* = 4, \**p* = 0.0257, \*\*\*\**p* < 0.0001. **c**, Amino-acid sequence alignment around mouse PER2 Ser977. PER2 orthologues from four species are shown above the dashed line, and mouse PER paralogues, mPER1 and mPER3, are shown below the dashed line. The GSK3β consensus phosphorylation motif, S-X-X-X-S-P, is highlighted in magenta. Numbers indicate mouse PER2 amino-acid positions. **d**, *In vitro* GSK3β phosphorylation assay using WT mPER2 and S977A, S981A, S977A/S981A and P982L mutants. Data are mean ± SEM; one-way ANOVA followed by Tukey’s post hoc test; *n* = 4-5, \*\*\*\**p* < 0.0001.

**Figure S5.**
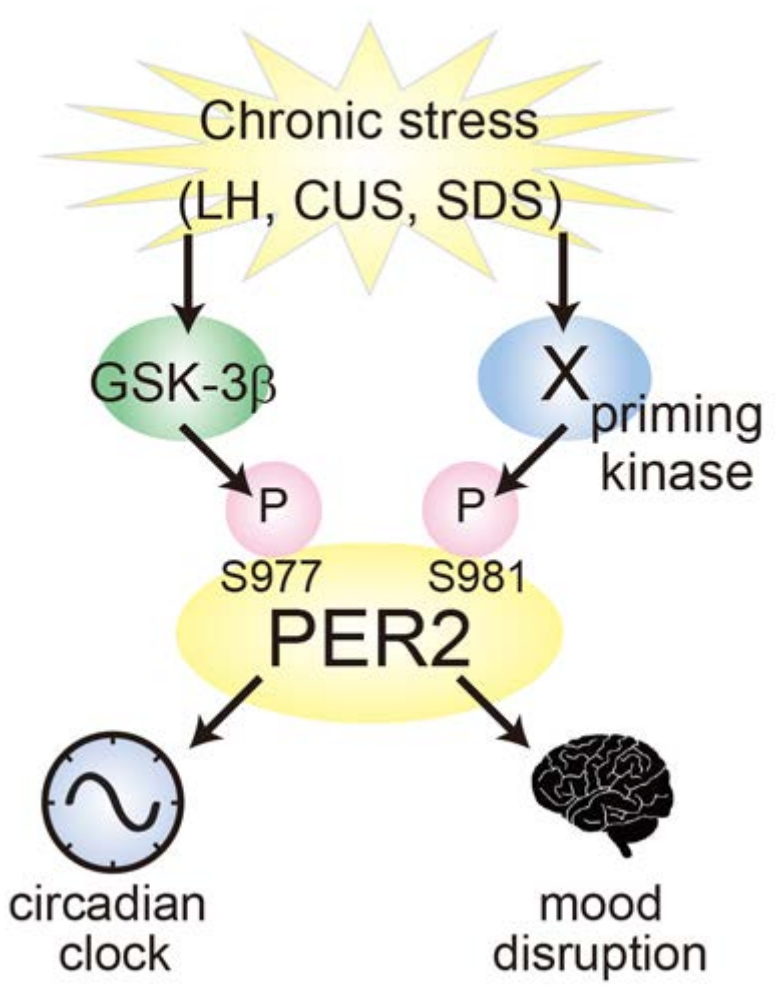
Working model linking circadian timing and mood-related behavioural regulation through PER2 phosphorylation. Chronic stress paradigms, including learned helplessness (LH), chronic unpredictable stress (CUS) and social defeat stress (SDS), increase GSK3β activity and may also activate a priming kinase that phosphorylates mPER2 at Ser981. Priming phosphorylation at Ser981 enables GSK3β-dependent phosphorylation of mPER2 at Ser977. PER2 phosphorylation thereby modulates both the circadian clock and mood regulation.

**Figure S6.**
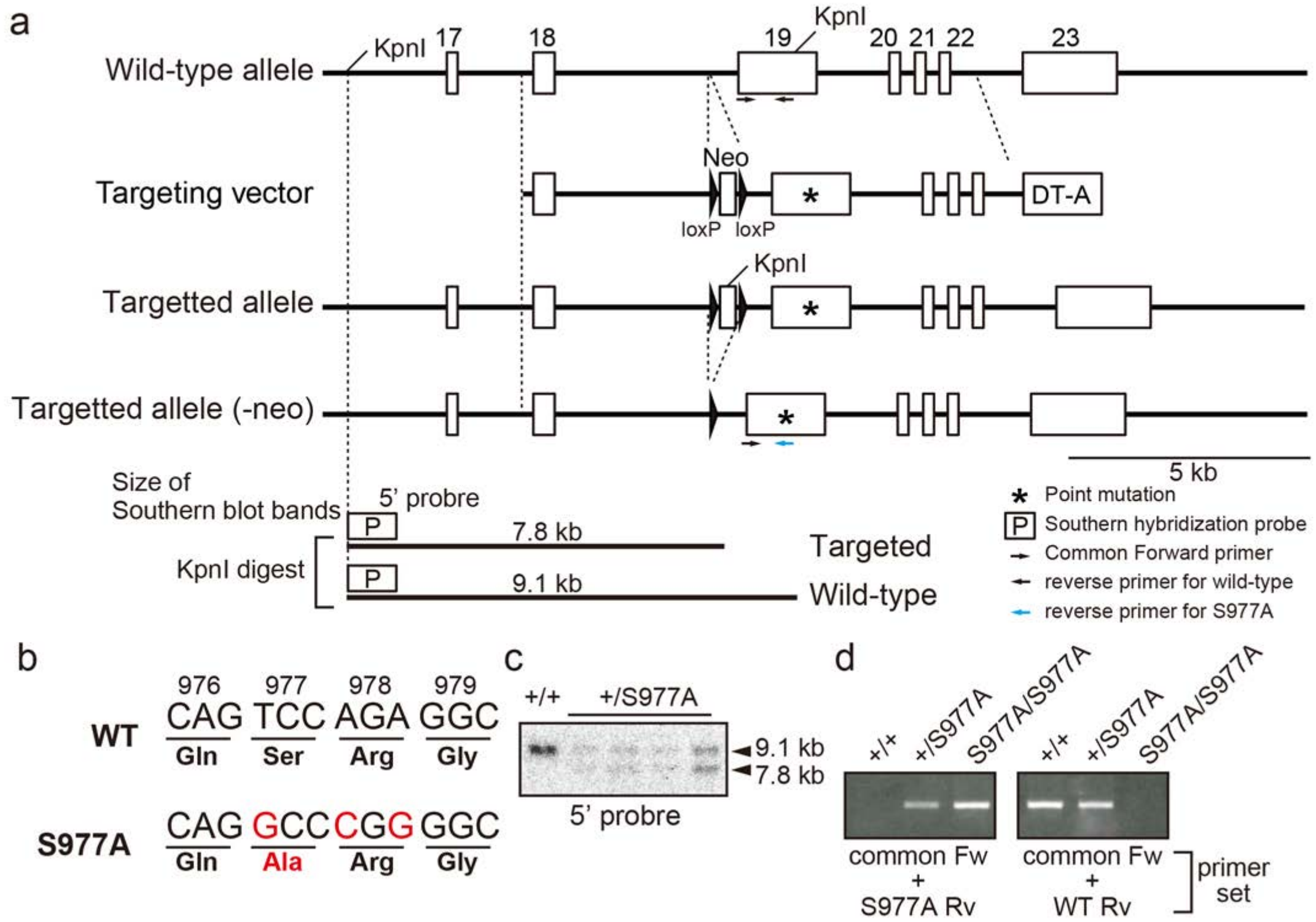
Generation of PER2 S977A knock-in mice. **a**, Gene-targeting strategy. Schematic representations of the WT mouse *Per2* locus, targeting vector, homologously recombined allele and recombined allele after deletion of the neo cassette are shown. **b**, Introduction of the S977A mutation into the mouse *Per2* locus. **c**, Southern blot analysis of mouse genomic DNA confirming homologous recombination. Genomic DNA from ES cells was digested with *Kpn*I and hybridized with the 5′ probe indicated in **a**. **d**, PCR genotyping of mutant mice. Genotype-specific fragments were amplified using the primer sets indicated in **a**, common Fw + S977A Rv or common Fw + WT Rv. A representative agarose gel image is shown.

**Figure S7.**
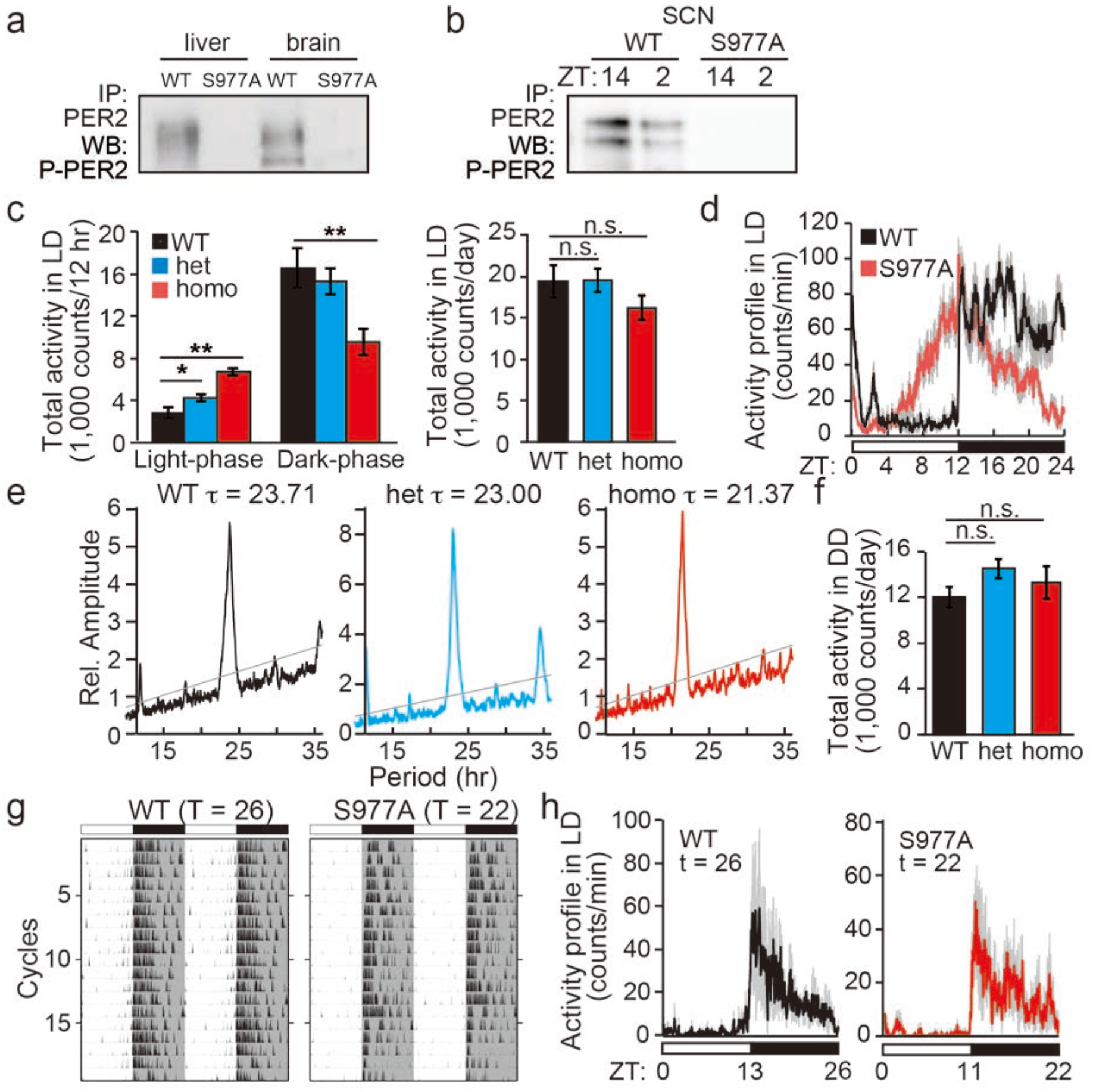
PER2 S977A alters PER2 phosphorylation and circadian locomotor activity. **a, b**, Immunoblot analysis of PER2 S977 phosphorylation *in vivo*. Total proteins were extracted from mouse liver and whole brain (**a**) or SCN (**b**), immunoprecipitated with an anti-pan-PER2 antibody and analysed by immunoblotting using an anti-phospho-PER2 antibody. **c**, Total locomotor activity under LD conditions and distribution of activity during the 12-h light and 12-h dark phases. Data are mean ± SEM; *n* = 13; n.s, not significant, \**p* < 0.05, ** *p*< 0.01 **d**, Daily activity profiles of WT and PER2 S977A mice under LD conditions. Activity was accumulated in 3-min bins over 7 days. Shading indicates the standard error of the mean. These data correspond to the WT and homozygous traces shown in Fig. 4b. **e**, Representative chi-square periodogram analysis. corresponding to Fig. 4a, c. Peaks above the dashed line, indicating the 95% confidence level, were considered significant circadian periods. τ indicates the free-running circadian period. **f**, Total locomotor activity under DD. **g**, Representative double-plotted locomotor activity rhythms under T-cycle conditions in WT mice under LD 13:13, T = 26, and PER2 S977A homozygous mice under LD 11:11, T = 22. Horizontal white and black bars above each actogram indicate light and dark phases, respectively. **h**, Daily activity profiles of WT and PER2 S977A mice under T-cycle conditions. Activity was accumulated in 3-min bins over 7 days. Shading indicates standard error of the mean; *n* = 5.

**Figure S8.**
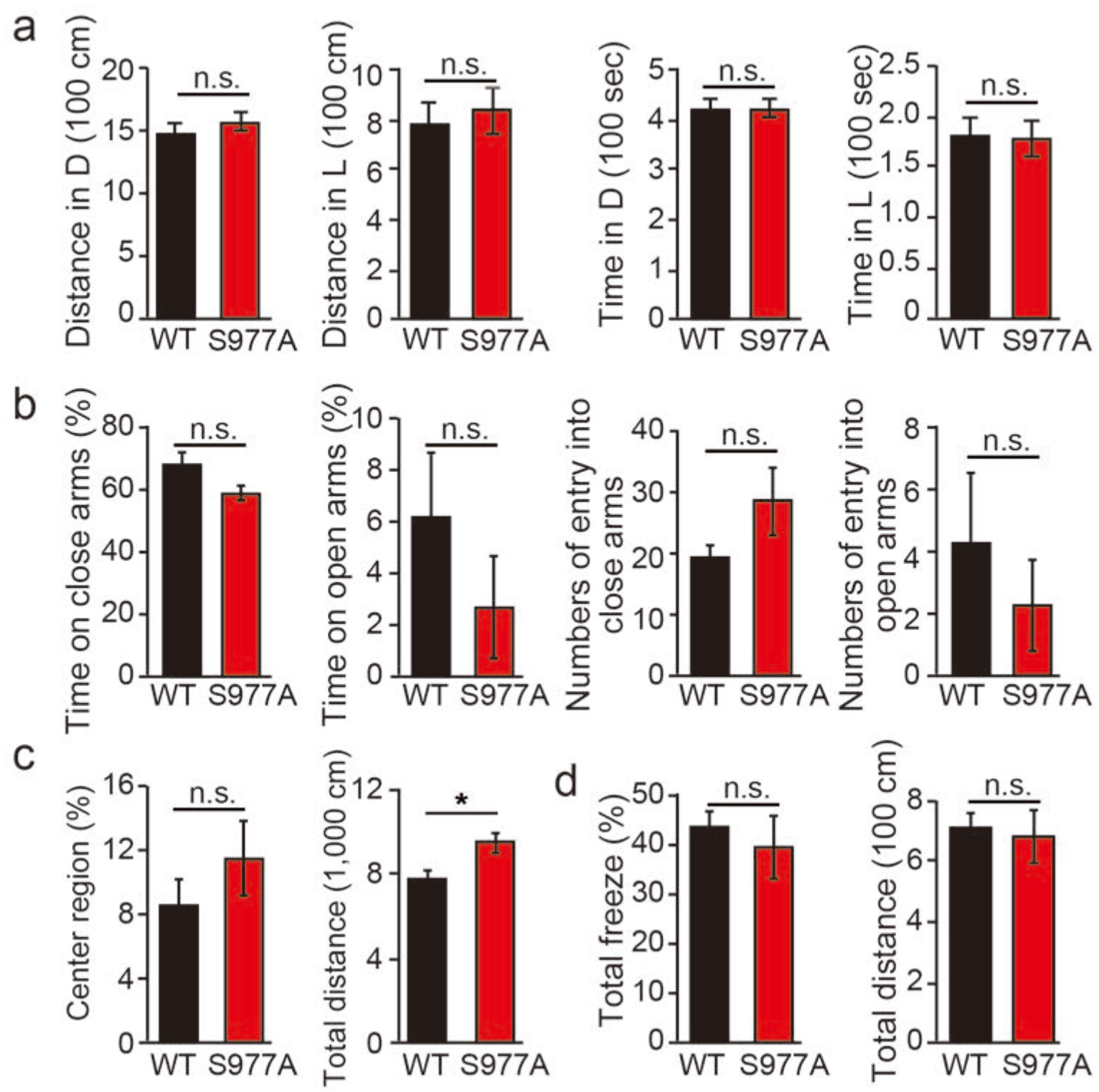
Behavioural test battery of PER2 S977A mice under stress-free conditions. Behavioural tests were performed to examine the effects of the PER2 S977A mutation under conventional stress-free conditions. WT, *n* = 13; PER2 S977A homozygous mice, n = 11. **a**, Light/dark transition test. Total distance travelled and time spent in the dark and light chambers are shown. D and L indicate dark and light chambers, respectively. **b**, Elevated plus maze test. Percent time spent in closed and open arms and the number of entries into each arm are shown. **c**, Open field test. Percent time spent in the centre region and total distance travelled are shown. (**d**) Forced swim test. Percent immobility and total distance travelled during the test are shown.

**Table. S1.** Information on RNA sample used for transcriptome analysis of the PER2 S977A PFC.

| sample | total tags | unmapped tags | % | mapped tags |  |  |  |  |  |
|  |  |  |  | all | % | uniquie | % | multi | % |
|---|---|---|---|---|---|---|---|---|---|
| WT#1 | 34,614,203 | 1,581,962 | 4.57 | 33,032,241 | 95.43 | 30,299,564 | 87.54 | 2,732,677 | 7.89 |
| WT#2 | 49,796,511 | 3,239,524 | 6.51 | 46,556,987 | 93.49 | 42,158,557 | 84.66 | 4,398,430 | 8.83 |
| S977A#1 | 40,591,790 | 2,112,844 | 8.44 | 38,478,946 | 94.79 | 35,053,759 | 86.36 | 3,425,187 | 8.44 |
| S977A#2 | 48,171,114 | 2,465,409 | 5.12 | 45,705,705 | 94.88 | 42,162,279 | 87.53 | 3,543,426 | 7.36 |

**Table. S2 List of genes upregulated in PER2 S977A mice in Fig. 6a**

**Table. S3 List of genes downregulated in PER2 S977A mice in Fig. 6a**

